# Cells are not sentences: rank-based tokenization in single-cell foundation models limits the capture of gene regulation

**DOI:** 10.64898/2026.12.16.774671

**Authors:** Zhengyuan Xue, Yicheng Gao, Yuhan Jia, Francesco Paolo Casale, Fabian J. Theis, Weixu Wang, Daniel Kotlarz

## Abstract

Single-cell foundation models (scFMs) learn representations of gene expression by treating cells as sequences of gene tokens, often ordered by expression rank. These models perform competitively in benchmarks of cell-type classification, yet they often provide limited improvements over simpler methods for regulatory network inference and perturbation prediction. Here we investigate whether these limitations relate to the gene relationships learned during pretraining. Specifically, we distinguish co-occurrence, reflecting shared rank contexts across cells, from co-variation, reflecting coordinated changes in expression levels. Two genes can occupy distant positions in expression-ranked sequences yet co-vary as a result of regulatory interactions. We thus test which relationships rank-based models learn and whether these model representations provide regulatory information beyond these statistical associations.

During training, rank-tokenized transformers aligned their gene geometry with rank co-occurrence rather than co-variation, whereas expression-based approaches aligned substantially better. In GRN inference evaluation, rank-tokenized models recovered the simulated GRN at near-chance levels, while expression-aware approaches achieved higher recovery. In real single-cell data, pretrained embeddings recovered ChIP-seq interactions comparably to atlas-scale PCA and co-occurrence. Across T-cell states, changes in model-derived gene similarities showed little correspondence with changes in CRISPRi effects. Their representations also did not improve over a simple mean baseline in perturbation-response prediction, compared to substantially larger gains from external gene knowledge. Thus, capturing ranking-derived associations did not translate into substantial additional performance for regulatory prediction.

These findings show that rank-tokenized training can reinforce gene co-occurrence without capturing co-variation caused by gene regulation. We identify expression encoding and training objectives as joint priorities for improving scFMs for regulatory inference and perturbation prediction. Our study exposes a limitation of adapting language-model formulations to single-cell data. Progress towards mechanistic cell modeling should therefore be assessed by whether alternative encoding approaches capture state-dependent gene regulatory effects, beyond their performance in cell-level classification and transfer.

## Introduction

Transformer-based natural language models learn the semantic meaning of text by predicting words from their context (Vaswani et al. 2017; Devlin et al. 2019). Their success has motivated single-cell foundation models (scFMs), which are pretrained on tens of millions of single-cell RNA sequencing (scRNA-seq) profiles and then applied to cell-type annotation, batch integration, gene-network inference and the prediction of genetic perturbation effects (Yang et al. 2022; Theodoris et al. 2023; Cui et al. 2024; Hao et al. 2024). To be adapted to the model architecture for natural language pretraining, each cell in the datasets must be firstly turned into a sequence format for tokenization. Geneformer ranks each cell’s genes by normalized expression and uses the ordered gene identities as the input sentence (Theodoris et al. 2023); Cell2Sentence writes the same ranking as text for a general-purpose language model (Levine et al. 2024); and scGPT pairs gene tokens with expression values that are binned within each cell (Cui et al. 2024). These models have also been proposed as potential building blocks for virtual cells, which aim to simulate cellular behaviour and predict responses to perturbations across biological contexts (Bunne et al. 2024; Adduri et al. 2025; Roohani et al. 2025).

Many tokenization schemes adapted from natural language models retain within-cell relative expression while discarding absolute magnitudes and their comparability across cells. Masked-token and next-token prediction objectives therefore learn from recurring patterns of within-cell relative expression, such as which genes tend to be highly expressed together; in rank-ordered inputs, this includes the co-occurrence of genes at neighbouring positions (Levine et al. 2021; Hacohen et al. 2026). In natural language, co-occurrence statistics shape word representations; for example, skip-gram with negative sampling implicitly factorizes a word–context pointwise mutual information (PMI) matrix (Levy and Goldberg 2014). Under the distributional hypothesis, words that appear in similar contexts tend to have similar meanings (Harris 1954; Firth 1957). The geometry of learned representations can thus reveal what structure a model has extracted from its training data and how it uses that structure. For example, language models represent days and months on circular manifolds that mirror the cyclic structure of the calendar and use them for calendar arithmetic (Engels et al. 2025).

However, similar patterns in cells can have several explanations: genes may be co-expressed because of shared cell identity, common upstream signals or direct regulatory interactions. If scFMs learn gene regulation, their gene representations should likewise reflect regulatory dependencies and support prediction of perturbation effects. Whether they do so has not been systematically examined. Similar expression ranks alone do not distinguish among these possibilities. The central question is therefore whether scFMs learn regulatory dependencies beyond the statistical associations present in their inputs (Fig. 1a).

**Fig. 1.**
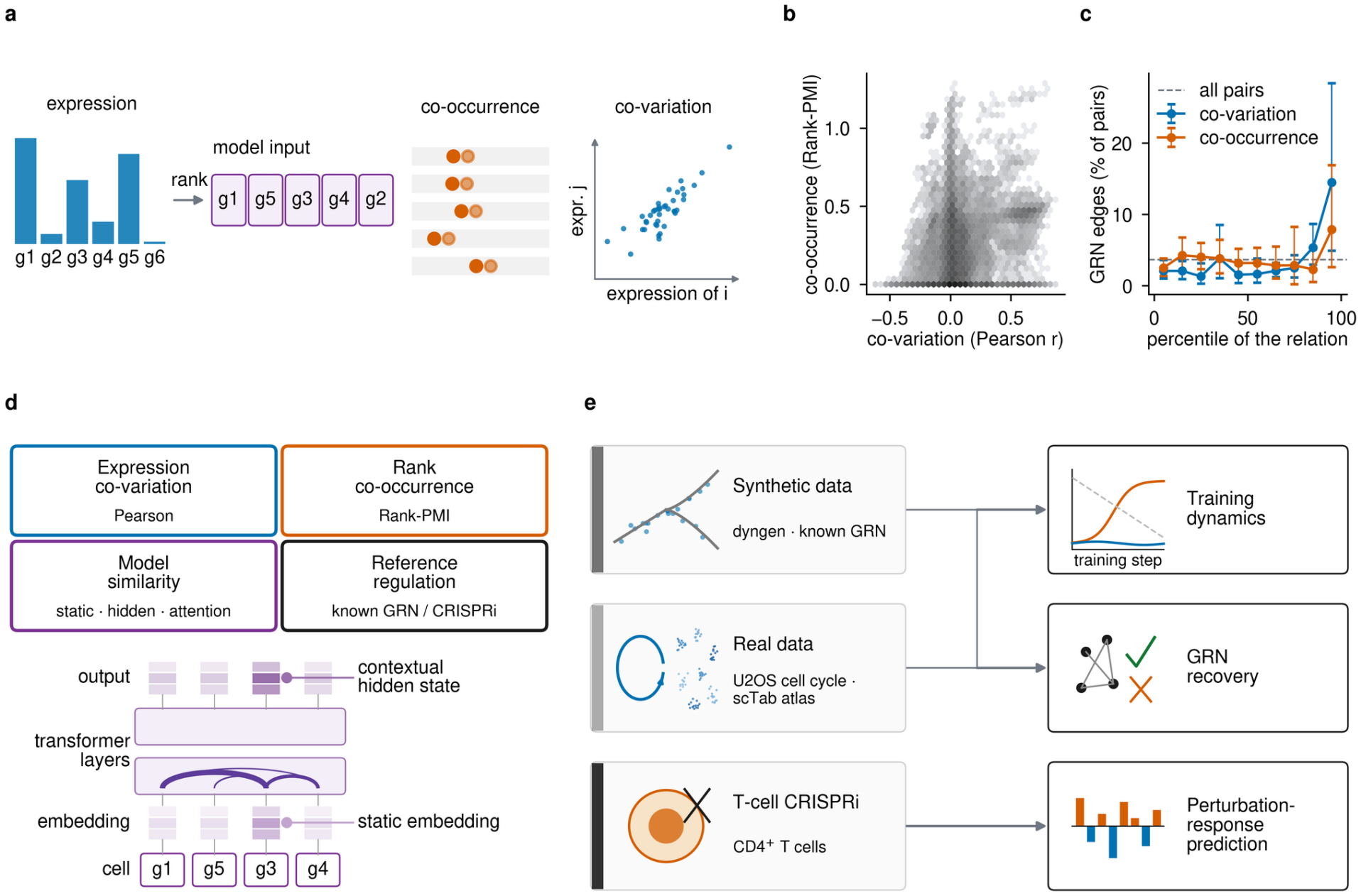
Problem framing and study overview. a, Rank-based tokenization converts a cell’s expression profile into an ordered sentence of gene tokens, which keeps each gene’s relative position but discards its expression magnitude. Two genes can then be related by co-occurrence, nearby positions in the rank-ordered gene lists of many cells, or by co-variation, correlated expression across cells. b, Co-variation and co-occurrence (Rank-PMI) of all gene pairs in simulated cells; darker hexagons hold more pairs. c, Percentage of TF–gene pairs that are edges of the simulated GRN, in deciles of co-variation and of co-occurrence; dashed line, all pairs. Error bars, 95% confidence intervals over TFs. d, The four gene–gene matrices compared in this study and the three gene-level similarities taken from the representations of a transformer-based scFM. e, Datasets and evaluation tasks used to assess what the models learn and whether their representations capture regulatory and perturbation information.

Existing benchmarks of downstream scFM performance provide only an indirect answer. Evaluations of these scFMs have reported limited gains over simple baselines in cell-state representation and annotation (Kedzierska et al. 2025; Boiarsky et al. 2024; Kendiukhov 2026), and in several perturbation-response benchmarks (Ahlmann-Eltze et al. 2025; Csendes et al. 2025; Wenteler et al. 2025). Increasing the size of the pretraining corpus does not consistently improve performance: in the settings examined, gains plateau at corpus sizes substantially smaller than current single-cell atlases, with no clear evidence of consistent data scaling laws (DenAdel et al. 2026). Furthermore, literature-derived embeddings can also perform competitively on gene- and cell-level tasks without pretraining on expressioned-based ordering. Comparisons of tokenization strategies and pretraining datasets further show that performance depends on how training information is represented and sampled, and how the tasks are defined (Haber et al. 2025). However, these results do not establish the source of the limitations. Cell-type representation and transfer can benefit from marker-gene features without requiring models to resolve regulatory dependencies, and recovery of static functional associations between gene pairs does not establish how the gene regulation dependencies change with cellular state. These evaluations therefore leave open whether the gene relationships learned from tokenized expression capture state-dependent regulatory effects.

Analyzing gene representations learned from scFMs is a direct way to assess whether these models capture regulatory dependencies. Such testing requires reference data for both regulatory associations and gene expression responses to perturbations. We therefore use three complementary settings. In simulated data with known GRNs generated by dyngen (Cannoodt et al. 2021), we track how gene–gene representation similarities emerge during training and test whether they recover the true network. In real cells, we train on U2OS cell-line cell-cycle data, and compare learned gene–gene similarities with ChIP-seq binding networks (Pratapa et al. 2020; Mahdessian et al. 2021). Finally, using a genome-wide CRISPRi Perturb-seq screen in resting and stimulated CD4^+^ T cells (Adamson et al. 2016; Dixit et al. 2016; Zhu et al. 2026), we test whether changes in gene–gene similarity between states track changes in measured CRISPRi effects, and whether scFM representations improve the prediction of perturbation responses in a published benchmark (Palla et al. 2026).

We find that rank-tokenized training favours co-occurrence, with larger training sets reinforcing this alignment without improving regulatory recovery. In zero-shot GRN recovery, pretrained embeddings perform comparably to PCA and co-occurrence computed from a large cell atlas, and in supervised prediction of ChIP-seq binding they offer no advantage over PCA. Across state-dependent CRISPRi analyses and multiple predictors, scFM representations add little beyond co-occurrence and co-variation. Together, these analyses show that rank tokenization-based training can strengthen gene co-occurrence structure without improving regulatory recovery, and contribute little beyond expression statistics. By linking learned gene–gene similarities to their value for regulatory inference and perturbation prediction, our study provides evidence to inform the design of input encoding and training objectives as priorities for improving scFMs. These findings also inform how scFMs might be developed into useful components of mechanistic virtual cell models.

## Results

### Evaluating gene–gene similarities learned by single-cell foundation models

To determine which gene–gene relationships scFMs learned, we distinguished co-occurrence in rank-ordered gene sequences from expression co-variation across cells (Fig. 1a). Co-occurrence refers to genes appearing at neighbouring positions due to their similar expression levels within a cell, whereas co-variation refers to statistical dependence between gene expression values across cells. Because rank-only models see only the order of genes within each cell, cross-cell expression co-variation is accessible to them only insofar as it is reflected in gene-rank patterns.

We first examined how these relationships differ and which better identifies known regulatory edges. We measured co-variation using Pearson correlations across cells and co-occurrence using positive pointwise mutual information within a rank window (Rank-PMI). These measures yielded two gene–gene matrices. In simulated cells with a known GRN, the two relations were nearly unrelated across gene pairs (Spearman correlation 0.11; Fig. 1b). Co-variation was more strongly associated with known edges. Among the 10% of TF–gene pairs with the strongest co-variation, 14.5% were network edges, against 7.9% for the strongest co-occurrence (Fig. 1c).

We compared these reference matrices with gene–gene similarities derived from three representations in transformer-based scFMs: static embeddings, contextual hidden states and attention weights (Fig. 1d, Methods). This comparison allowed us to ask which statistics each model representation reflects, and whether the tokenization scheme shapes the type of gene–gene relationship a model learns.

We evaluated regulatory relevance using a simulated GRN, a ChIP-seq reference network and measured CRISPRi effects (Fig. 1e). We first asked whether model representations tracked co-occurrence or co-variation during training (Fig. 2). We then assessed network recovery in simulated and experimental scRNA-seq data (Fig. 3) and tested whether the representations captured CRISPRi effects across stimulation states in CD4^+^ T cells (Fig. 4). Finally, we evaluated how much each representation contributed to perturbation-response prediction (Fig. 5).

**Fig. 2.**
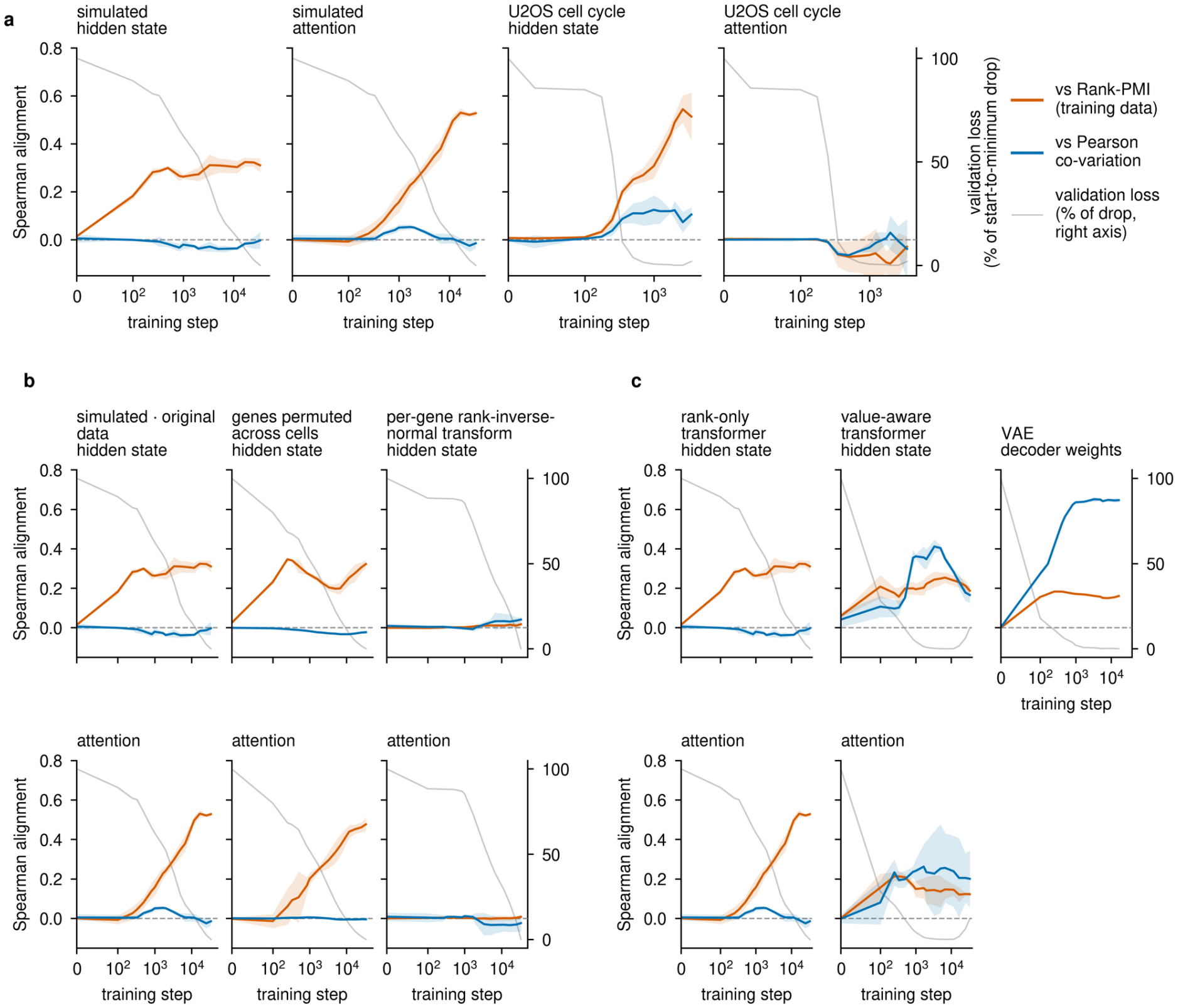
Alignment of gene representations with rank co-occurrence and co-variation during training. a, Alignment of hidden states and attention with rank co-occurrence and co-variation over the course of training, on simulated and U2OS cell cycle data; grey, validation loss; shaded bands, s.d. over three seeds. b, The same training dynamics on the simulated data after permuting each gene across cells, and after a per-gene rank-inverse-normal transform. c, Training dynamics of rank-only and value-aware transformers and a variational autoencoder (VAE) trained on the simulated data; for the VAE, the gene representation is its decoder weights.

**Fig. 3.**
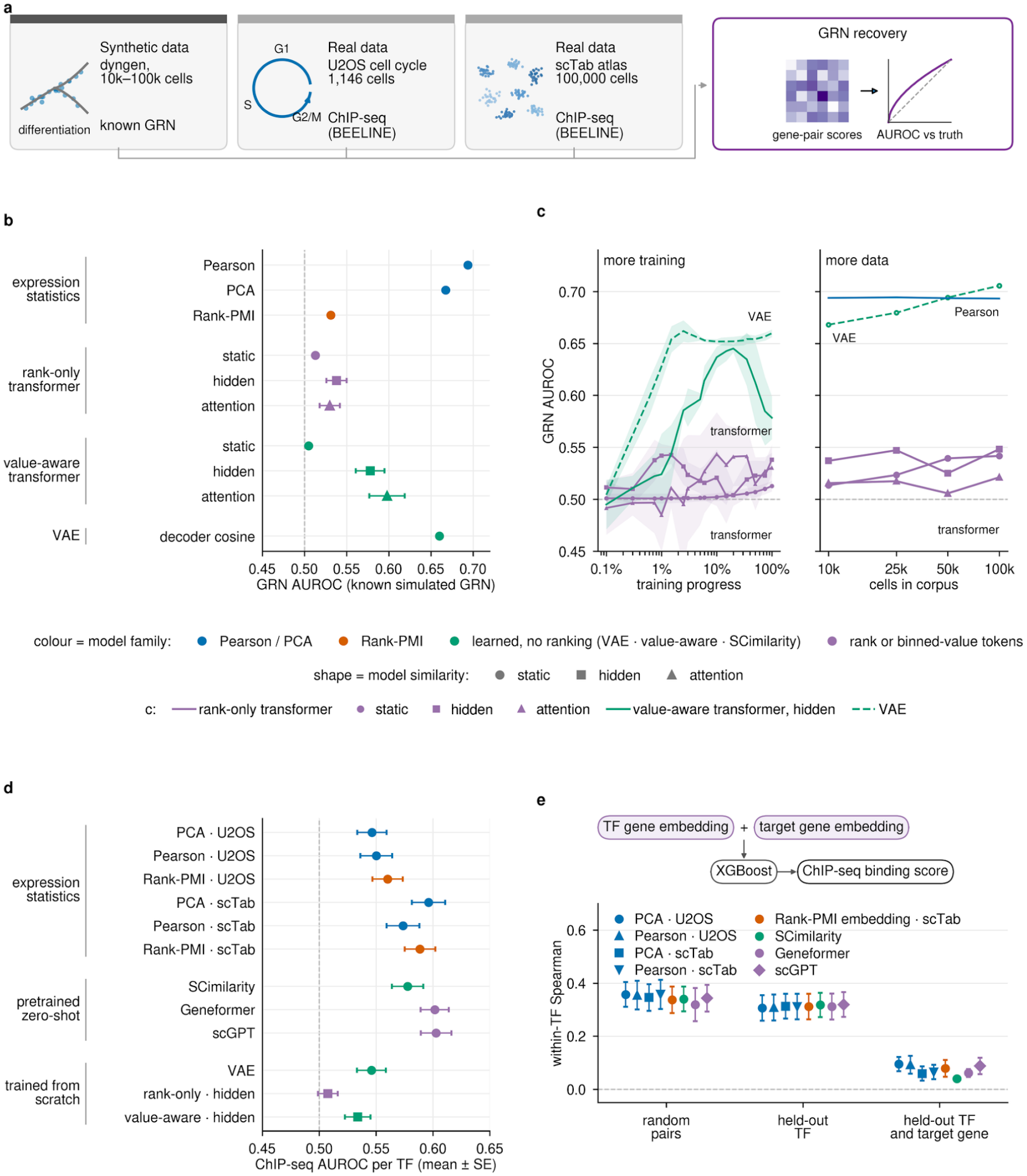
Recovery of gene regulation from gene representations and expression statistics in simulated and real data. a, Evaluation design: gene-pair scores from each representation are compared with a known simulated network and with human reference ChIP-seq GRN. b, Recovery of the simulated gene regulatory network by expression statistics and by learned representations. Error bars in b and bands in c, s.d. over three training seeds. c, GRN recovery along training (left) and across nested training corpora of 10,000 to 100,000 cells (right) for the three model similarities of the rank-only transformer, with the hidden state of the value-aware transformer and the VAE for reference; the corpus series shows the masked gene-token objective and the base model, the other objective and model sizes are in Supplementary Fig. 3c,d. d, Recovery of human ChIP-seq targets by expression statistics of the U2OS cells and of downsampled scTab cell atlas, by pretrained scFMs and by models trained from scratch on U2OS cells; per-TF AUROC, mean ± s.e. over 47 TFs. e, Prediction of ChIP-seq binding from gene embeddings by a supervised XGBoost predictor, on random pairs, on held-out TFs and on held-out TFs and target genes; with the TF held out, the predictor receives the target gene’s vector alone. Within-TF Spearman correlation between predicted and observed binding scores, mean ± s.e. over 13 TFs.

**Fig. 4.**
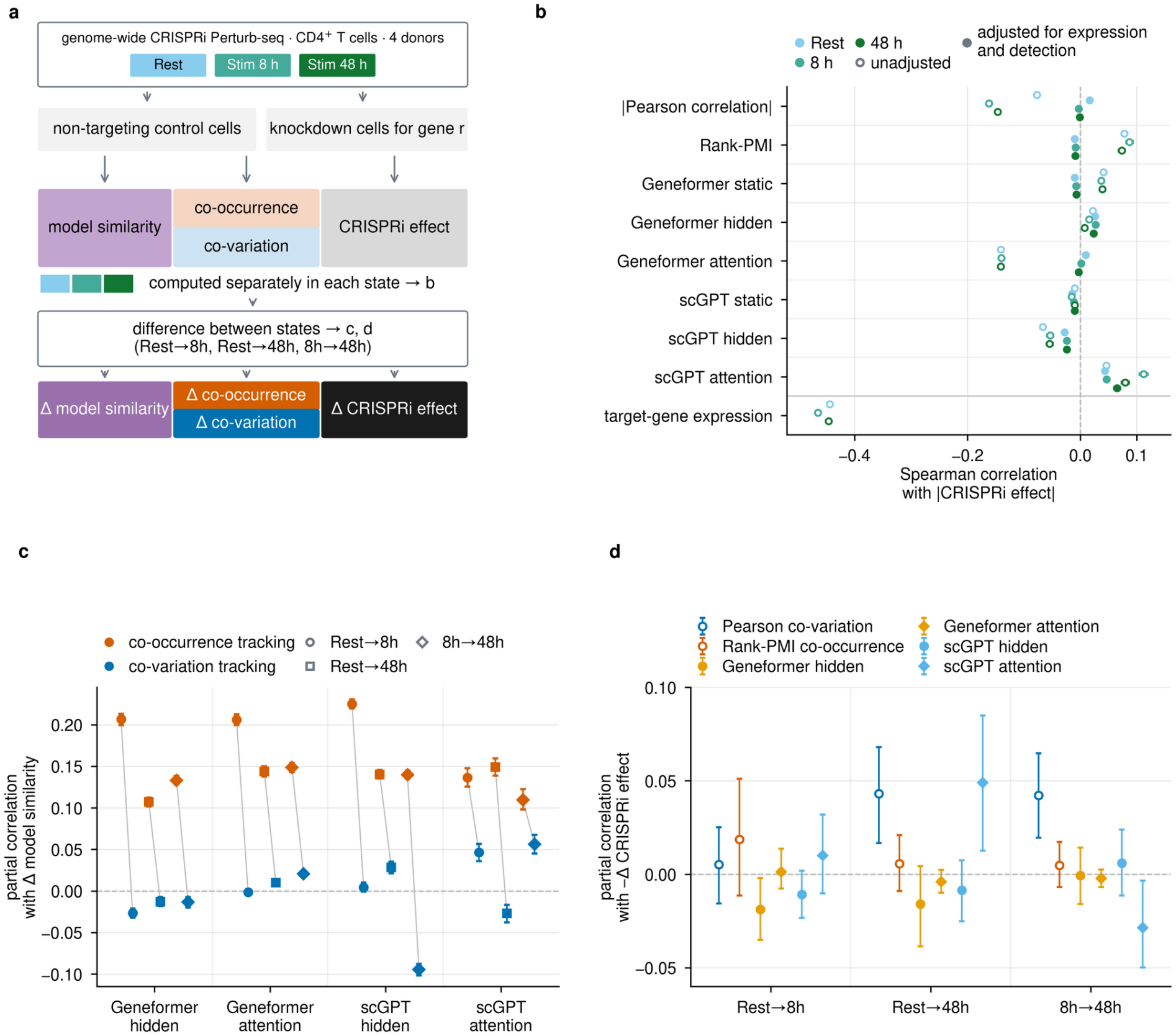
scFM gene–gene similarity compared with co-occurrence, co-variation and CRISPRi effects within and across T-cell states. a, Experiment design of the original dataset and study design for panels b–d. b, Correlation of the absolute CRISPRi effect with model similarity, absolute co-variation and co-occurrence within each state: Spearman correlation (open markers) and partial correlation of their ranks given the ranks of the mean expression and detection rate of the knocked-down gene and of the target gene (filled markers). Bottom row, Spearman correlation of the mean expression of the target gene with the absolute CRISPRi effect. c, Partial correlation of changes in model similarity with changes in co-occurrence and with changes in co-variation, after removing the average change of each knocked-down gene and of each target gene. d, Partial correlation between the change in each relation and the negative change in CRISPRi effect, after removing the average change of each knocked-down gene and of each target gene, on pairs with a detectable CRISPRi effect in either state; positive values mean that the relation follows the effect. Error bars in c and d, 95% confidence intervals from 1,000 bootstrap resamples of knocked-down genes.

**Fig. 5.**
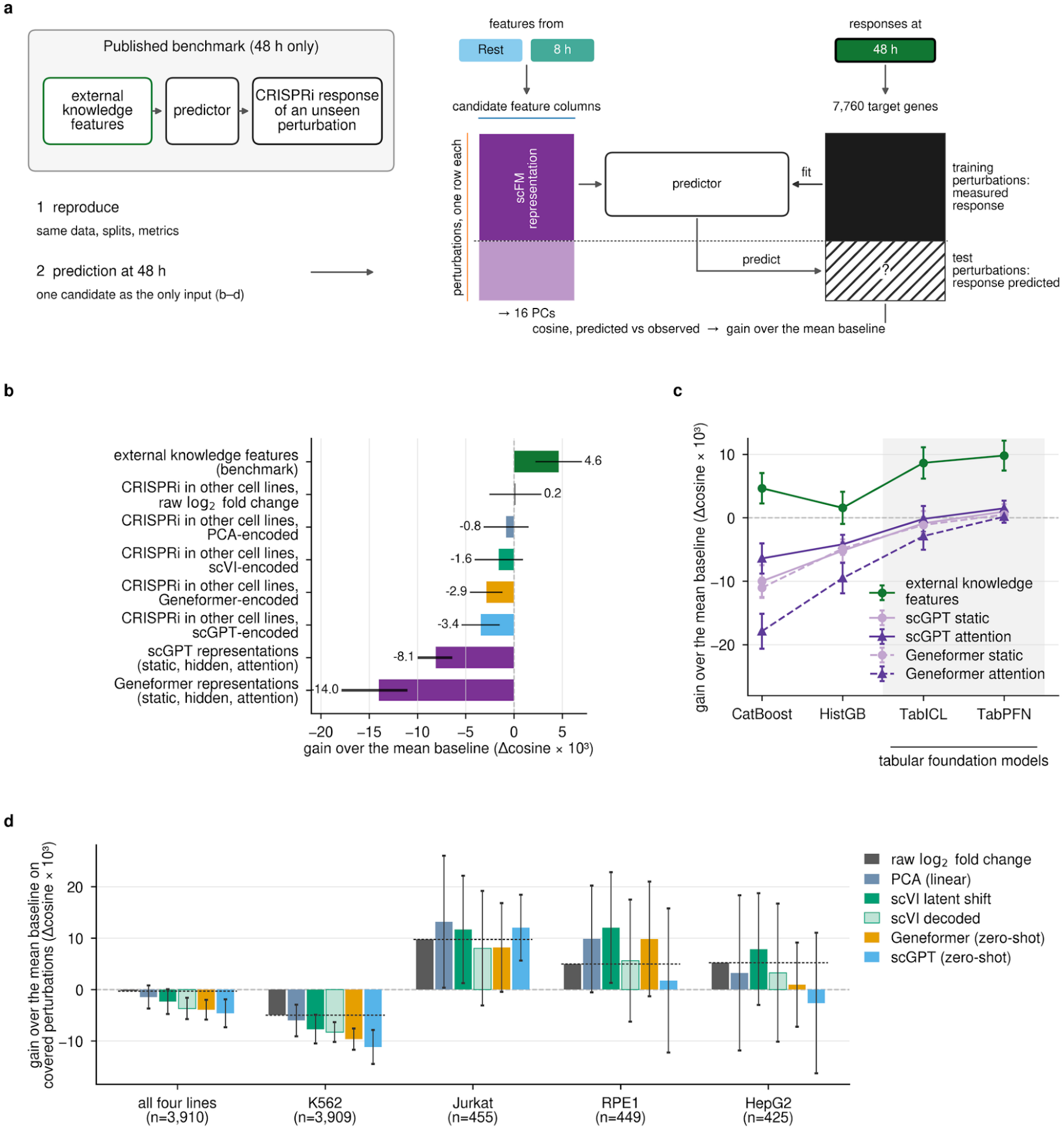
Contribution of scFM representations and other gene information to the prediction of CRISPRi responses. a, Design: a published perturbation-response benchmark. Responses 48 h after stimulation are predicted from one candidate representation of the perturbed gene, measured at rest and 8 h. b, Gain in cosine similarity between predicted and observed responses over the mean baseline, for each type of gene information as the only input of the predictor. Error bars, 95% confidence intervals over the ten splits; the two scFM rows show the mean over static embedding, hidden state and attention, with their range as bar. c, The same gain for the benchmark’s external knowledge features and scFM representations under four predictors. Error bars, 95% confidence intervals over the ten splits. d, Gain from CRISPRi responses of other cell lines used raw or after encoding the perturbed cells with PCA, scVI or pretrained scFMs, on the perturbations covered by each source. Dashed lines, raw responses; error bars of the encoded responses, 95% confidence intervals of their difference from the raw responses.

### Rank-only transformers preferentially track rank co-occurrence instead of co-variation

We first asked whether rank-only transformers, which take only ranked lists of gene tokens as input, more closely tracked rank co-occurrence or expression co-variation during training. We trained these models from scratch with a masked language modeling (MLM) objective on dyngen-simulated cells and on scRNA-seq data of U2OS cells across the cell cycle (Fig. 2a).

On the simulated data, we quantified alignment as Spearman correlation between model-derived and reference gene–gene similarities. Hidden states aligned with Rank-PMI early in training, whereas attention aligned only later, and both strengthened their alignment as training progressed, reaching final correlations of 0.31 for hidden states and 0.53 for attention. In contrast, alignment with Pearson co-variation remained close to zero throughout training for both representations. In U2OS cells, hidden states again aligned more closely with Rank-PMI than with Pearson co-variation. Attention showed little alignment with either reference. In both datasets, static embeddings showed little change during training, with only weak alignment with co-occurrence in the final epochs on simulated data (Supplementary Fig. 1).

Rank co-occurrence can arise in two ways. Genes with similar abundance tend to fall within the same rank window even if their expression levels are independent. We call this abundance-driven co-occurrence. Genes whose expression rises and falls together across cells can also share a rank window. We call this co-variation-driven co-occurrence. We tested these explanations using two ablations of the simulated data (Fig. 2b). First, we independently permuted each gene’s counts across cells. This disrupted cross-gene correlations while preserving each gene’s marginal distribution and largely preserving Rank-PMI (Supplementary Fig. 2, Methods). Hidden states and attention aligned with Rank-PMI at 0.32 and 0.48, respectively, close to the original values of 0.31 and 0.53. Both showed near-zero alignment with co-variation. Second, we applied a rank-based inverse normal transformation (RINT) to each gene’s counts across cells. This removed gene-specific abundance differences while largely preserving rank correlations. Hidden-state alignment reached only 0.04 for Pearson co-variation and remained near zero for Rank-PMI. Attention showed near-zero alignment with both references. Static embeddings aligned weakly with both references in all three corpora (Supplementary Fig. 1). These results suggest that abundance-driven co-occurrence accounts for much of the learned geometry.

We next tested whether models that encode expression values could learn co-variation from the same cells (Fig. 2c). We compared the rank-only transformer with a size-matched value-aware transformer and a variational autoencoder (VAE), tracking alignment with both references alongside validation loss. The value-aware transformer used a fixed gene order and predicted masked, binned expression values. The VAE reconstructed expression values directly. We used each gene’s decoder weights as its embedding, following LDVAE (Svensson et al. 2020). We trained all three models on 8,632 simulated cells and computed similarities on 1,348 validation cells (Methods). Hidden states and attention in the value-aware transformer aligned more closely with co-variation than their rank-only counterparts. Hidden-state similarity reached a Spearman correlation of 0.41 with co-variation within the first 10% of training steps. This alignment declined later in training. Attention peaked earlier for both references and varied across random seeds. Static embeddings in both transformers showed little change in alignment with either reference (Supplementary Fig. 1). Within the first 10% of training steps, VAE embeddings reached a Spearman correlation of 0.64 with co-variation and showed little alignment with co-occurrence. Encoding expression values thus improved the models’ ability to capture co-variation early in training.

Together, these results indicate that rank-only transformers preferentially capture rank co-occurrence arising from gene-specific expression distributions, even when cross-gene co-variation is ablated. Value-aware models, by contrast, aligned more closely with Pearson co-variation, indicating that this behaviour stems from rank-only inputs combined with token-prediction objectives rather than from the transformer architecture itself.

### Basic similarities match or exceed scFM representations in GRN recovery

Having established that rank-only representations preferentially track co-occurrence, we next asked whether they recover known regulatory relationships. We used two reference GRNs, in which the regulator and the target of each edge are known, for synthetic and real data (Fig. 3a). In the simulation, the reference is the designed network in dyngen that generated the data. For real scRNA datasets from humans, the reference is the BEELINE human ChIP-seq network, which lists for each TF the genes with a ChIP-seq binding peak at their promoter, compiled across human cell types (Pratapa et al. 2020). Gene pairs were then scored using cosine similarity from model embeddings and PCA, or their Pearson co-variation/Rank-PMI. GRN recovery was quantified by the AUROC of gene-pair scores against edges in the simulated GRN or ChIP-seq reference network.

Across 10,000 simulated cells, all three rank-only representations showed near-chance performance (mean AUROC: 0.51–0.54), comparable to Rank-PMI (Fig. 3b). In contrast, methods capturing expression-level information achieved substantially higher AUROCs, including Pearson co-variation (0.69), PCA (0.67), and VAE (0.66). Value-aware hidden states and attention representations from transformer models performed moderately better than chance (0.58–0.60), whereas their static embeddings remained near chance. Together, these results indicate that rank-only representations fail to recover the underlying regulatory structure in synthetic data, in contrast to approaches that retain or leverage expression-level information.

Increasing the number of training epochs and expanding the simulated training corpus failed to resolve this deficit (Fig. 3c). During training, all three representations from the rank-only transformer remained near chance, whereas the VAE embedding and hidden states from the value-aware transformer recovered better regulatory signals in early epochs (Fig. 3c, left). We then trained the same rank-only transformer and VAE on nested corpora of 10,000 to 100,000 cells, subsampled from one dyngen simulation of the same GRN (Methods). Across these sizes, the static embedding, hidden states and attention of rank-only transformers remained near chance (AUROC 0.51–0.55), whereas the VAE rose from 0.67 to 0.71 (Fig. 3c, right).

Neither replacing MLM with next-token prediction nor increasing model depth and parameter count improved recovery (AUROC 0.47–0.57, Supplementary Fig. 3c,d). False positives became increasingly enriched for gene pairs with high co-occurrence (Supplementary Fig. 3b). Longer training and larger datasets thus strengthened alignment with co-occurrence without improving regulatory inference.

We next examined whether large-scale pretraining improved the recovery of human ChIP-seq targets from scRNA-seq data (Fig. 3d). We used three pretrained scFMs that read cells differently: Geneformer, a transformer over rank-ordered gene tokens; scGPT, a transformer over gene tokens paired with binned expression values; and SCimilarity, a cell encoder that reads expression values without ranking genes. We trained a VAE, a rank-only transformer and a value-aware transformer from scratch on U2OS data. We compared their embeddings with Rank-PMI, Pearson correlation and PCA similarity computed from 1,146 U2OS cells or 100,000 scTab cells (Fischer et al. 2024). We subsampled the scTab partitions while preserving their cell-type composition (DenAdel et al. 2026).

U2OS PCA and Pearson co-variation both reached an AUROC of 0.55, and Rank-PMI was marginally higher (AUROC 0.56). In contrast, embeddings from pretrained models achieved higher performance (SCimilarity: 0.58, Geneformer and scGPT: 0.60; Supplementary Table 1). This gain is consistent with the modest gains reported in a recent benchmark (Ye et al. 2026). Statistics of 100,000 scTab cells reached the performance of the pretrained scFMs (PCA 0.60, co-variation 0.57, Rank-PMI 0.59). Models trained from scratch on U2OS remained at or below its PCA baseline. Fine-tuning the pretrained models on the U2OS dataset also did not improve their performance (Supplementary Tables 2 and 3). Together, embeddings from pretrained scFMs improved ChIP-seq target recovery over statistics of the 1,146 U2OS cells (P ≤ 0.001 against U2OS PCA), but performed comparably to statistics of a larger expression corpus.

We examined how the rank window affected the performance of co-occurrence scores. With a window of K = 100, Rank-PMI on scTab achieved an AUROC of 0.54. AUROC increased as we widened the window to 500, 1,000 and 2,048 genes (Supplementary Table 2). With the window widened to a 2,048-gene input sentence, so that two genes co-occur whenever both are among a cell’s 2,048 highest-ranked genes – the input window of Geneformer V1 – it reached 0.59, nearly the same as the pretrained Geneformer (P ≥ 0.49). The same results held in the corpus used by Geneformer pretraining itself (K = 100: 0.55, K = 2,048: 0.59). Thus, co-occurrence across a longer gene sentence recovered ChIP-seq targets substantially better than local rank proximity and approached the performance of the pretrained embeddings.

To test whether the embeddings recover ChIP-seq targets through the same information as Rank-PMI with K = 2,048, we regressed each TF’s ranked embedding similarities on its atlas co-occurrence scores and evaluated the residuals. Adjusting for Rank-PMI with K = 2,048 reduced Geneformer and scGPT AUROCs from approximately 0.60 to 0.57–0.58, more than adjustment for atlas co-variation alone; adjusting for both produced little further decrease. Atlas PCA showed a similar reduction (Supplementary Table 2). Thus, a substantial component of the associations supporting zero-shot target recovery was shared with Rank-PMI with K = 2,048 computed from the expression corpus.

A gene-pair score tests one relation at a time. However, GRN inference in practice often uses gene representations as inputs to a learned link predictor (Yuan and Bar-Joseph 2019; Huynh-Thu et al. 2010; Moerman et al. 2019). We therefore trained an XGBoost regressor to predict a TF’s ChIP-seq binding score at a target gene from the concatenated vectors of the two genes, for 13 TFs and about 20,000 pairs, under splits of increasing strictness. Gene pairs were split at random, or by held-out TF and held-out target gene, so that in the strictest split a test pair shared neither gene with any training pair (Park and Marcotte 2012) (Fig. 3e). Different embeddings and statistics gave similar levels of performance in different splits. In the strictest case, when both the TF and the target genes were unseen, every representation fell to 0.04–0.10 (PCA of the U2OS data: 0.095, scGPT: 0.088, Geneformer: 0.061, scTab PCA: 0.059, scTab rank-PMI (K = 2,048): 0.079). No scFM embeddings exceeded the U2OS PCA (Supplementary Table 4). Thus, the gains in unsupervised AUROC did not extend to supervised prediction of binding between unseen genes.

In simulated data, rank-only models recovered the known GRN at near-chance levels. Expanding the training corpus strengthened alignment with rank co-occurrence and the associated false positives without improving network recovery. In experimental data, pretrained embeddings outperformed statistics computed from 1,146 U2OS cells. However, PCA on 100,000 scTab cells and co-occurrence over wider rank windows matched the pretrained embeddings. In the supervised XGBoost analysis, when both TFs and target genes were held out, PCA on the 1,146 U2OS cells performed at least as well as the zero-shot embeddings and scTab statistics. These results suggest that much of the zero-shot advantage reflects statistics available from large scRNA-seq datasets.

### Across T-cell states, changes in scFM similarity track rank co-occurrence more closely than CRISPRi effects

The ChIP-seq analysis assessed recovery of TF-target binding, leaving open whether scFM gene representations reflected the causal transcriptional consequences of genetic perturbation. We therefore used genome-wide CRISPRi Perturb-seq in primary human CD4^+^ T cells, measuring the effects of knocking down 4,770 genes in three states: resting cells, 8 hours after stimulation, and 48 hours after stimulation (Fig. 4a; Zhu et al. 2026).

We first examined how co-variation and co-occurrence related to detectable CRISPRi effects. Co-variation and co-occurrence were nearly unrelated across gene pairs (Supplementary Fig. 4a). Gene pairs with a detectable CRISPRi effect were enriched among pairs with high co-variation instead of high co-occurrence: 1.9% of the top 10% of gene pairs with the strongest co-variation had a detectable effect at 48 h, against 0.5% for the strongest co-occurrence and 0.85% of all pairs (Supplementary Fig. 4b).

We next asked which gene–gene relationship correlated most strongly with CRISPRi effect size within each state. We defined the effect as the log_2_ fold change in target gene t after knockdown of gene r. We computed Spearman correlations between the absolute effect and each of the following measures: co-occurrence, absolute co-variation, Geneformer and scGPT similarities, and target gene expression (Fig. 4b). We sampled eligible pairs without filtering for a detectable effect (Methods). Target gene expression showed the strongest negative correlation with effect size. We therefore calculated partial correlations adjusting for the mean expression and detection rate of both genes. After adjustment, correlations with co-variation and Geneformer attention fell to near zero. Only scGPT attention and Geneformer hidden states retained small positive correlations. Within-state associations thus largely reflected expression differences. They also could not distinguish state-specific regulation from relationships shared across states.

Hidden states and attention change with the cells a model reads and are meant to capture context-dependent gene relationships (Theodoris et al. 2023; Cui et al. 2024). We therefore turned to changes between two states, asking first which data relation (co-variation or co-occurrence) the change in model similarity follows (Fig. 4c) and then whether it follows the change in CRISPRi effect (Fig. 4d). For each transition (rest to 8 h, rest to 48 h and 8 h to 48 h), we subtracted the earlier value from the later one. We calculated partial correlations between changes in model similarity and changes in each reference statistic (Methods). Changes in the hidden-state and attention similarities of both models followed the change in co-occurrence (Fig. 4c). All 12 combinations of model similarity and transition gave positive partial correlations, from 0.107 to 0.225, with all 95% confidence intervals above zero. Partial correlations with the change in co-variation were smaller in every combination and took either sign, from −0.095 to 0.056. Pretrained scFMs thus only weakly capture changes in gene co-variation between cell states, consistent with their alignment with co-occurrence in previous sections.

Finally, we asked whether scFMs tracked changes in CRISPRi effects between states. Most pairs showed no detectable effect in either state. To reduce attenuation by measurement noise (Supplementary Fig. 5), we restricted this analysis to pairs with a detectable effect in at least one state (Fig. 4d). A detectable effect is defined as adjusted P below 0.1 in at least one of the two states in the differential-expression test (Zhu et al. 2026). To compare pair-specific changes, the average change of each knocked-down gene and of each target was subtracted from both quantities (Methods). We report the partial correlation between the change in each relation and the change in CRISPRi effect. For gene-pair specific changes, co-variation followed the change in CRISPRi effect in the two transitions that span 48 h, with partial correlations of 0.043 and 0.042. scGPT attention followed it from rest to 48 h (0.049), but ran against it from 8 h to 48 h with partial correlation −0.029. From rest to 8 h no relation exceeded 0.02; co-occurrence was the highest (0.019). The partial correlation from the hidden states of both models and Geneformer attention stayed between −0.019 and 0.006 in every transition.

Within each state, target gene expression accounted for much of the association between gene–gene similarities and CRISPRi effect sizes. Across states, changes in model similarity tracked changes in co-occurrence more closely than changes in co-variation. This pattern did not translate into consistent tracking of changes in CRISPRi effects. The scFMs tested provided little additional information about these effects beyond co-occurrence or co-variation.

### scFM representations offer limited gains in perturbation-response prediction

In common perturbation prediction tasks, however, scFM representations are mostly used as input to a supervised predictor that forecasts the response to perturbations not seen in training (Ahlmann-Eltze et al. 2025; Csendes et al. 2025). We therefore asked whether scFM representations, used in this way, improve prediction. On the same CD4^+^ T-cell dataset, we adapted a released benchmark for predicting responses to unseen perturbations (Palla et al. 2026; Fig. 5a). We first reproduced its mean baseline and recovered all four published metrics within one published standard deviation to make sure the code and data are consistent with the released results (Supplementary Fig. 6).

The published benchmark predicts responses 48 h after stimulation and describes each perturbed gene by external features that are the same in every state. We followed its splits and its prediction target, in which the response of a perturbation is the vector of CRISPRi effects of the perturbed gene on all target genes. All scFM representations used as inputs to the predictor were computed from non-targeting control cells at rest and 8 h after stimulation (Fig. 5a; Methods). Each candidate representation is scored by its gain in the cosine similarity between predicted and observed responses over the mean baseline, which is the mean 48-h response of the training perturbations.

When used as the sole input, scFM representations yielded lower predictive accuracy for 48-h responses than the mean baseline (Fig. 5b). Averaged over static embeddings, contextual hidden states and attention, scGPT and Geneformer representations lowered the cosine similarity between predicted and observed responses by 8.1 × 10^−3^ and 14.0 × 10^−3^. The benchmark’s external knowledge features, comprising ESM protein embeddings, BioGPT text embeddings, STRING network embeddings, DepMap CRISPR dependency profiles and cell-painting profiles, were the only input that exceeded the mean baseline, by 4.6 × 10^−3^. We also tested the measured responses to the same perturbations in four other cell lines: genome-wide CRISPRi in K562 cells, and essential-gene screens in RPE1 cells (Replogle et al. 2022) and in Jurkat and HepG2 cells (Nadig et al. 2025). As raw log_2_ fold changes, these responses matched the mean baseline, +0.2 × 10^−3^. When encoded by PCA, scVI or the pretrained scFMs, the gain was 0.8–3.4 × 10^−3^ below zero, with a confidence interval that excluded zero for the Geneformer and scGPT encodings.

We also tested whether contextual representations, which differ between states, would outperform static embeddings from the same model (Supplementary Fig. 7). Across other predictors and other representations of the response, hidden states and attention gave no consistent gain over the static embedding of the same model (Methods). The choice of representation extracted from an scFM therefore made little difference to the prediction.

The ranking of the inputs held across predictors (Fig. 5c). With two tree-based models CatBoost and HistGB, and the two tabular foundation models TabICL and TabPFN, the gain of the external gene features was 4.6, 1.6, 8.7 and 9.8 × 10^−3^, with a confidence interval above zero for every predictor except HistGB. The static embeddings and attention of scGPT and Geneformer fell below the mean baseline with the two tree models, matched it with TabICL, except Geneformer attention, which stayed below it, and exceeded it by at most 1.5 × 10^−3^ with TabPFN.

Finally, we asked whether encoding the perturbed cells of another cell line improves on their raw responses. We compared the raw log_2_ fold changes from K562, Jurkat, RPE1 and HepG2 cells with five encodings of the same perturbed cells: PCA, the latent shift and the decoded responses of scVI trained on each cell line, and the cell embeddings of pretrained Geneformer and scGPT (Fig. 5d). On the perturbations covered by all four lines, every encoding had a lower gain than the raw responses, by 1.2–4.4 × 10^−3^, and the confidence interval of the difference excluded zero for the decoded scVI responses and for the Geneformer and scGPT embeddings; the same three encodings lay below the raw responses on the 3,909 perturbations covered by K562. On Jurkat, RPE1 and HepG2, which cover about 450 perturbations each, the confidence intervals were wide and none of the fifteen differences excluded zero. The evidence for a loss of predictive value thus depended on the set of perturbations evaluated.

With gradient-boosted trees, scFM representations yielded less accurate predictions of 48-h responses than the mean baseline. With tabular foundation models, gains over the baseline were marginal at best. External gene features outperformed the baseline. Encoding measured perturbation responses with a pretrained scFM also reduced their predictive value in the K562 analysis. This finding complements recent evidence that scFM performance tracks how well a model preserves local expression structure (Hou et al. 2026). In our tests, neither pretraining nor contextualization consistently improved supervised prediction over the mean baseline.

## Discussion

Language-model architectures were brought to single-cell biology on the premise that a cell can be written as a sentence of gene tokens and that a transformer trained on such sentences will absorb the structure of the transcriptome, including gene regulation (Theodoris et al. 2023; Cui et al. 2024). In text, word order is the signal. In a rank-ordered gene sentence, order is derived: it records how each gene compares with the others in the same cell and discards the magnitude from which co-variation across cells is built. Thus, although rank-based tokenization performs competitively in benchmarks of cell-type classification and perturbation prediction (Haber et al. 2025), it remains unclear which gene–gene relation a transformer learns from rank-tokenized sentences, whether that relation recovers regulation, and whether it carries information about the effects of perturbing a gene on its regulatory targets.

We examined which gene–gene relationships rank-tokenized transformers learned during training and whether these representations supported GRN inference and perturbation prediction. Rank-only models tracked co-occurrence instead of co-variation during training. This preference parallels co-occurrence-based word embedding learning (Levy and Goldberg 2014), and complements evidence of tokenizer-dependent performance of scFMs in different task settings (Haber et al. 2025).

In the GRN recovery test, the embeddings from pretrained scFMs performed comparably to PCA and co-occurrence computed from a large cell atlas in terms of unsupervised AUROC, and did not exceed PCA on the smaller dataset of 1,146 U2OS cells in supervised prediction of ChIP-seq binding. In our analysis, a substantial component of the signal supporting ChIP-seq target recovery in pretrained embeddings overlapped with Rank-PMI with K = 2,048, which can be measured directly in large expression corpora without transformer pretraining. This overlap helps explain the modest gains reported in recent benchmarks evaluating scFMs on GRN inference (Ye et al. 2026).

The perturbation analyses extended this distinction between learned associations and regulatory information to causal gene perturbation effect prediction. Across T-cell states, changes in Geneformer and scGPT gene–gene similarities tracked co-occurrence more closely than changes in gene co-variation or measured CRISPRi effects. In a reproduced benchmark across different predictors, scFM representations did not consistently outperform the mean baseline. These results extend previous reports of limited gains over simple perturbation-prediction baselines (Ahlmann-Eltze et al. 2025; Csendes et al. 2025). Language models that integrate expression profiles with protein–protein interaction networks perform competitively on gene- and cell-level tasks (Gao et al. 2025), and in perturbation-response prediction (Gao et al. 2025; Wang, Mahmoudieh, et al. 2026). Together with our results, this shows that interaction networks and other biological knowledge remain important inputs as long as it is unclear what information an scFM representation contributes. Here, contextual gene–gene similarities and learned encodings provided little benefit, whereas external gene knowledge improved prediction.

Our results connect the gene–gene similarities learned during pretraining to performance in regulatory inference and perturbation prediction. Comparing model representations with co-occurrence, co-variation, reference networks and perturbation effects provides a way to test what a model learns. In our simulations, increasing the number of training cells reinforced rank co-occurrence without improving network recovery. Our analysis covered a limited set of pretrained models, cell types and perturbation contexts. Whether these findings extend to other architectures and experimental systems remains open. Future work should test how expression encoding and training objectives affect the recovery of state-dependent regulation.

## Methods

We asked which statistical relationship model similarities tracked during training, whether these similarities recovered known regulatory edges and whether they tracked or predicted the effects of CRISPRi knockdowns in T cells.

### Definitions of major terms

#### Rank tokenization

A rank-tokenized single-cell foundation model (scFM) writes each cell as the list of its detected genes in decreasing order of normalized expression, so the position of a gene records its rank in that cell and its expression magnitude is discarded. We compare the gene–gene similarity of a model with two relations computed from the same cells, co-variation and co-occurrence.

#### Co-variation

The co-variation *ρ*_*ij*_ of genes *i* and *j* is the Pearson correlation of their log-normalized expression across cells.

#### Co-occurrence and Rank-PMI

Two genes co-occur in a cell when their positions in the rank-ordered gene list of that cell differ by at most *K*. With pos_*n*_(*i*) the position of gene *i* in the list of cell *n* and *N* the number of cells, the co-occurrence frequency is

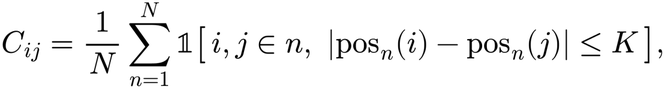

with *C*_*ii*_ set to 1 for every gene. When every cell lists all genes, as in the simulated data and the U2OS training-dynamics model, *C*_*ii*_ = 1 holds by definition. When a cell lists only its detected genes or its highest-ranked genes, the observed *C*_*ii*_ is the fraction of cells listing gene *i*, and setting it to 1 is a convention. Rank-PMI is the positive pointwise mutual information of the co-occurrence frequencies (Levy and Goldberg 2014),

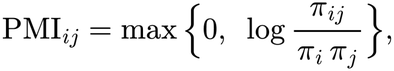

where 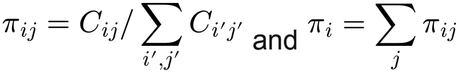 the diagonal of the Rank-PMI matrix is set to zero. When co-occurrence is compared with model similarity, *K* covers about a quarter of the genes in a list: *K* = 100 for the simulated data, *K* = 559 for the U2OS training-dynamics model and *K* = 1,000 for the T-cell analyses. When Rank-PMI is scored against the U2OS ChIP-seq reference (Fig. 3d), two genes co-occur in a cell when both are among its 2,048 highest-ranked genes (the input sentence of Geneformer V1) instead of within a window of positions.

#### Model similarity

A transformer that reads gene tokens gives three representations of a gene, and each defines a similarity *s*_*ij*_ between two genes. The static embedding **w**_*i*_ of gene *i* is its row of the input embedding table and is the same in every cell. The hidden state **h**_*in*_ of gene *i* in cell *n* is the final-layer output at the token of that gene, and 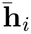 is its mean over the cells in which the gene has a token. The attention 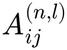 from gene *i* to gene *j* in cell *n* and layer *l* is the softmax attention weight with the token of *i* as query and the token of *j* as key, averaged with equal weights over the *H* attention heads of the layer,

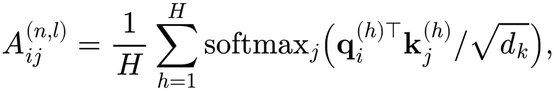

where 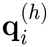 and 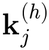 are the query and key vectors of head *h* and *d*_*k*_ is their dimension; the attention is zero when either gene has no token in the cell. The static, hidden-state and attention similarities are

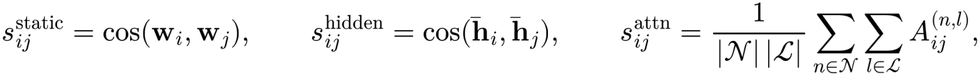

where 𝒩 is the set of cells used and ℒ is the last layer, or the last two layers for Geneformer. For simulated and U2OS data, we symmetrized attention as 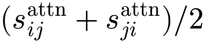. For the CD4^+^ T cells it was kept directed, from the knocked-down gene to the target gene, with the diagonal set to zero and the matrix of each state min–max scaled. Models without gene tokens, such as a variational autoencoder (VAE), SCimilarity or PCA, give one vector per gene, and their similarity is the cosine between these vectors.

#### Alignment

The alignment of a model similarity with Rank-PMI or with co-variation is the Spearman correlation between the two over gene pairs *i*< *j*, or over a random sample of pairs where stated.

#### CRISPRi effect

In the perturbation analyses a gene pair consists of a knocked-down gene *r* and a target gene *t*. The CRISPRi effect *β*_*rt*_ of *r* on *t* in a cell state is the log_2_ fold change of *t* between cells carrying a guide against *r* and non-targeting control cells of the same state. Knockdown of an activator lowers its targets while the two genes co-vary positively, and knockdown of a repressor raises its targets while the two genes co-vary negatively. In both cases the CRISPRi effect and co-variation have opposite signs, so a relation that follows the CRISPRi effect as co-variation does changes with the negative of the change in CRISPRi effect; Fig. 4d and Supplementary Fig. 5 use this sign.

#### Partial correlation

The partial correlation between two quantities given a set of control variables is the Pearson correlation between their residuals after ordinary least-squares regression of each quantity on the control variables and an intercept. For quantities *u* and *u*′ and control variables *Z* we write it pcor(*u, u*′ | *Z*).

#### Changes between cell states

For a quantity *u*_*rt*_ of a gene pair that is measured in an earlier state *σ*_1_ and in a later state *σ*_2_, its change is 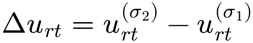, z-scored over the pairs of the transition. Here *u* stands for any of the four pairwise quantities, the CRISPRi effect *β*, Rank-PMI, co-variation *ρ* or a model similarity *s*. Because each CRISPRi effect is measured against the non-targeting cells of its own state, Δ*β*_*rt*_ describes how the effect of knocking down *r* on *t* differs between states. Differencing removes what stays constant within a pair.

#### Removing gene-wide changes

The change in a pair also contains changes that belong to one of its genes, such as a gene whose expression, and with it its co-occurrence and model similarity with all other genes, changes, or a target that responds more strongly to many knockdowns in the later state. These gene-wide changes do not describe the relation between *r* and *t*, and they make pairs that share a gene dependent (Aronow et al. 2015); evaluations of perturbation-response prediction likewise remove the response shared across perturbations (Viñas Torné et al. 2026). Every z-scored change was therefore replaced by its deviation from the average change of its knocked-down gene and of its target gene, 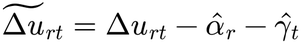 where 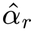 and 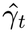 are the least-squares estimates of one additive term per knocked-down gene and one per target gene. This also removes the changes in mean expression and detection rate of both genes.

### Data

#### Simulated data

Single-cell data with a known GRN were simulated with dyngen (Cannoodt et al. 2021) from a bifurcating backbone with 31 TFs, 264 target genes and 100 housekeeping genes (395 genes), using 1,000 wild-type simulations, a total simulation time of 1,000, a census interval of 1, the SSA-ETL algorithm with τ = 300/3,600 and random seed 42, which yielded 100,000 cells of mRNA counts. Expression was normalized to 10^4^ counts per cell and log1p-transformed; no genes were removed. The reference GRN consists of the 445 directed edges of the simulated feature network after removal of self-loops.

Nested corpora of 10,000, 25,000, 50,000 and 100,000 cells were drawn from the 100,000 cells by stratified sampling over branch, pseudotime decile and simulation, with strata of fewer than three cells merged across simulations; cells were shuffled once within each stratum (seed 42) and largest-remainder proportional quotas were taken in order, so each smaller corpus is contained in each larger one. Each corpus was split within strata into training and validation cells (seed 42 plus corpus size): a stratum of n cells gave ⌊0.8n⌋ cells, at least one, to training and the rest to validation, and a stratum of at least ten cells set a further 10% of its cells aside.

Because stratification includes the simulation, most strata of the 10,000-cell corpus hold one or two cells (6,842 and 1,099 of 8,166), so this corpus was split into 8,632 training and 1,348 validation cells; the 20 cells set aside by the seven strata with at least ten cells were not used.

#### U2OS cell cycle dataset

We used 1,146 U2OS cells expressing the FUCCI cell-cycle reporter, profiled by full-length single-cell RNA sequencing (Mahdessian et al. 2021) and processed as in the RegVelo cell-cycle workflow (Wang, Hu, et al. 2026): spliced counts were used as expression, and genes with fewer than 10 spliced counts in total were removed, leaving 15,249 genes. Expression was normalized to 10^4^ counts per cell and log1p-transformed. The analyses of released models used a 2,233-gene panel, the union of each cell’s 200 most highly expressed genes. PCA gene loadings were computed from the z-scored expression of these genes, clipped at 10, with 50 components; PCA similarity is the cosine between loading vectors.

#### Pretraining-scale corpora

The scTab corpus (Fischer et al. 2024) is a curated subset of the CELLxGENE Census (CZI Cell Science Program et al. 2024) with 22.2 million cells and 19,331 genes; scGPT was pretrained on cells from the same Census. We used a 100,000-cell evaluation panel drawn by proportional stratified sampling over dataset, tissue, cell type and donor (seed 42) from the test split of the released scTab partitions of DenAdel et al. (2026), which divide the full corpus 80/10/10 into training, validation and test cells. For corpus Rank-PMI each cell was normalized to 10^4^ counts and divided by each gene’s non-zero median over the panel before ranking, as in the Geneformer tokenizer (Theodoris et al. 2023). Corpus co-variation is the Pearson correlation of log1p expression normalized to 10^4^ counts over the same cells, and corpus PCA loadings are the leading 50 eigenvectors of that correlation matrix. Genecorpus-30M, the pretraining corpus of Geneformer V1 (Theodoris et al. 2023), is distributed as rank-ordered gene-token sequences of 27,406,216 cells truncated at 2,048 tokens and without expression values; we sampled 200,000 sequences uniformly (seed 20261015) and computed Rank-PMI with K = 100 and 500 and with K = 2,048, in which two genes co-occur when both are in the 2,048-token sequence.

Genome-wide CRISPRi Perturb-seq of CD4^+^ T cells. We used the genome-wide CRISPRi Perturb-seq screen of primary human CD4^+^ T cells from four donors in three states, resting and stimulated for 8 h or 48 h (Zhu et al. 2026; GEO GSE314342). Non-targeting control cells carrying a single guide and passing the authors’ quality control were extracted per donor and state (313,989, 303,457 and 322,089 cells). Within each donor and lane they were split 80/10/10 into training, validation and extraction sets (seed 20260913). All model similarities and reference statistics were computed on the extraction set: 31,392; 30,344 and 32,205 cells for Rest, 8 h and 48 h, and attention on a panel of 2,000 of these cells per state, sampled within donors in proportion to their numbers of cells. The analysis universe of 11,549 genes comprises genes in the released count matrix that are present in both the Geneformer and the scGPT vocabularies and are either tested as differential-expression targets or knocked down in all three states.

CRISPRi effects were taken from the authors’ differential-expression statistics computed with DESeq2 (Love et al. 2014), together with the adjusted P value of the same test. A knocked-down gene was retained if, in each of the three states, its on-target knockdown was significant, at least two guides were used, and none of the authors’ flags for neighbouring-gene knockdown, distal off-target effects, low target expression or single-guide estimates was raised; 4,770 genes passed and lie in the universe.

For each state, three sets of statistics were computed from the extraction cells over the universe genes. For Rank-PMI, each cell’s detected universe genes were ordered by decreasing count, and two genes co-occur in a cell when their positions differ by at most K = 1,000, about a quarter of the 3,452–3,995 universe genes a cell detects on average.

Co-variation was computed from log1p expression normalized to 10^4^ counts summed over the universe genes. Each gene’s mean log-normalized expression and detection rate, the fraction of cells with a non-zero count, were also recorded.

## Models

### Rank-only transformer

Each simulated cell was written as the full permutation of its 395 genes sorted by decreasing count, so undetected genes occupy the last positions; token identifiers 0 and 1 were reserved for padding and masking. The model is a post-layer-normalization transformer encoder with a learned absolute position embedding, model dimension 256, 6 layers, 8 attention heads, feed-forward dimension 1,024, GELU activation, dropout 0.1 and a linear output layer over the gene vocabulary (5,043,853 parameters), implemented in PyTorch (Paszke et al. 2019). It was trained by masked gene-token prediction: 15% of positions were selected, of which 80% were replaced by the mask token, 10% by a random gene and 10% left unchanged, and the cross-entropy loss was computed on the selected positions. Training used AdamW (Loshchilov and Hutter 2019) with a constant learning rate of 10^−4^, weight decay 0.01, gradient-norm clipping at 1.0 and batch size 128 for 500 epochs (33,500 steps) on the 8,632 training cells of the 10,000-cell corpus, with three seeds. Sixteen checkpoints were saved between step 0 and step 33,500.

#### Value-aware transformer

The value-aware transformer keeps the genes in a fixed order and encodes each cell’s expression with the value encoder of scGPT (Cui et al. 2024): the non-zero counts of a cell were binned into 50 levels at that cell’s quantiles, zero counts were assigned level 0, and each level was embedded by two linear layers with ReLU and layer normalization and added to the gene and position embeddings. The transformer stack is identical to that of the rank-only model. For training, 15% of positions were masked by setting their value to −1, a linear head predicted their level, and the loss was the mean squared error on masked positions (5,008,385 parameters, 0.70% fewer than the rank-only model). It was trained with the optimizer settings of the rank-only model for 33,500 steps with three seeds.

#### Variational autoencoder

The VAE (Kingma and Welling 2014) maps log-normalized expression through two hidden layers of 512 units with ReLU and dropout 0.1 to a 128-dimensional latent space and decodes with a bias-free linear layer (647,296 parameters). Its loss was the mean squared reconstruction error plus 0.1 times the Kullback–Leibler divergence, optimized with AdamW at learning rate 10^−3^, weight decay 0.01 and batch size 256 for 500 epochs (16,500 steps) with three seeds. The VAE’s gene similarity is the cosine between rows of its decoder weight matrix.

#### Models trained on U2OS cells

For Fig. 2a and Fig. 3d, genes were restricted to the union of each cell’s 200 most highly expressed genes among those with at least 10 spliced counts (2,209 genes; the 2,233-gene panel above follows the same rule and differs only in how equal counts at the 200th position were ordered). Each cell was written as the full permutation of these genes sorted by decreasing count, with ties broken by small random jitter, and a rank-only transformer with the architecture and training settings of the simulated-data model was trained, the U2OS training-dynamics model. Cells were split by cell-cycle phase into 917 training, 115 validation and 114 held-out cells (seed 42), and training ran for 3,500 steps with three seeds. As a matched control, a value-aware transformer with the same architecture, genes, cells and training budget was trained by masked value regression on expression binned into 50 non-zero quantile levels plus a level for zero counts. For Fig. 3d, a VAE was also trained on the log-normalized expression of all 15,249 genes with Adam (Kingma and Ba 2015) at learning rate 10^−3^, batch size 64 on each of two GPUs and dropout 0.1. Thirty-six configurations, with latent dimension 32, 64 or 128, hidden width 256 or 512, two or three hidden layers and Kullback–Leibler weight 0.01, 0.1 or 0.5, were screened for 30 epochs; the three with the lowest loss were retrained for 200 epochs, and the one with the lowest final loss was kept: latent dimension 128, hidden width 256, two hidden layers and Kullback–Leibler weight 0.01 (seed 42).

#### Released scFMs on U2OS cells

We used three released models without fine-tuning (zero-shot). For Geneformer V2-316M (Theodoris et al. 2023; Chen et al. 2026), the static embedding is the row of the input embedding table for a gene’s token, with gene symbols mapped to Ensembl identifiers through the Geneformer dictionaries. For scGPT whole-human (Cui et al. 2024), it is the row of the encoder’s gene-embedding table. SCimilarity v1.1 (Heimberg et al. 2024) is a cell encoder that does not rank genes; its gene vector is the gene’s column of the first encoder layer.

#### Fine-tuning on U2OS cells (Supplementary Table 3)

Geneformer V2-316M was fine-tuned by masked gene-token prediction with masking probability 0.15 and the first two encoder layers frozen. It was trained with AdamW at learning rate 2 × 10^−5^, effective batch size 16 and gradient clipping at 1.0 for 15 epochs. scGPT was fine-tuned from the whole-human checkpoint of its zero-shot row by masked expression-value prediction with mask ratio 0.4 and 51 value bins. It was trained with Adam at learning rate 10^−4^, batch size 4, dropout 0.2 and gradient clipping at 1.0 for 15 epochs. SCimilarity was fine-tuned with a triplet margin loss (Schroff et al. 2015) with margin 0.05 on cell-cycle phase labels, drawing anchors, positives and negatives within each batch of 256 cells, for 100 epochs at learning rate 10^−3^. Static embeddings were extracted after fine-tuning as before. Before training, each loaded model reproduced its zero-shot cosine matrix to within 10^−3^.

Released scFMs on CD4^+^ T cells. We used Geneformer V2-104M and scGPT whole-human without fine-tuning. Geneformer inputs were produced with the official tokenizer, which normalizes counts by library size and by the gene medians of its pretraining corpus and ranks genes, with at most 4,096 tokens including the start and end tokens. scGPT inputs were the non-zero genes of each cell, with expression binned into 51 levels by the official data collator and sampled to at most 1,200 tokens with a per-cell seed. Hidden states were averaged over all extraction cells in which the gene appears, and attention over the 2,000-cell panel. For scGPT, last-layer attention was reconstructed from the query and key projections, which reproduces scGPT’s own attention weights. Static embeddings do not differ between states and therefore do not enter the analyses of state changes.

### Training dynamics and data-structure ablations

#### Simulated data

All model similarities were computed in evaluation mode on the 1,348 validation cells; no training choice depended on these cells. The hidden state was taken after the final layer normalization and L2-normalized in each cell before averaging over cells and again after. Attention is the softmax weight of the last layer. Rank-PMI and co-variation were computed on all 10,000 cells: Rank-PMI with K = 100, about a quarter of the 395 genes, from the full count-ranked gene lists the model reads, with undetected genes last; and co-variation from log-normalized expression. Alignment was computed over all 77,815 gene pairs. The loss curve in Fig. 2 is the validation loss, computed at each checkpoint on the 1,348 validation cells with eight fixed masks per cell, in which all selected positions are masked. The value-aware transformer and the VAE were evaluated on the same validation cells, on which their validation loss was also computed at every checkpoint (Fig. 2c); the validation loss of the value-aware transformer reaches its minimum between 15% and 35% of training and rises by 9% by the end.

#### U2OS cells

The loss curve was computed on the 115 validation cells with the eight-mask protocol of the simulated data. Rank-PMI used K = 559, a quarter of the 2,209 genes in each sentence, computed on the same full rankings the model reads; with K = 2,048, 95% of gene pairs would co-occur in more than 99% of cells. Alignment was computed on 100,000 gene pairs sampled at random (seed 42). For Fig. 2a, hidden states and attention were computed on the 114 held-out cells, and Rank-PMI and co-variation on all 1,146 cells.

#### Data-structure ablations

Two altered versions of the 10,000-cell corpus were constructed from the raw counts, each with a random generator seeded 777 (Supplementary Fig. 2 shows both on a toy example). To remove co-variation, each gene’s counts were permuted independently across cells. This keeps each gene’s distribution, and with it its typical position in the within-cell ranking (Spearman correlation 0.99 between the per-gene mean ranks before and after) and the co-occurrence that arises from similar abundance (Spearman correlation 0.90 between the Rank-PMI matrices), while it removes all dependence between genes (95th percentile of the absolute Pearson correlation 0.020, the level of independently permuted pairs). To remove the co-occurrence that arises from similar abundance while keeping co-variation, counts were dequantized by adding uniform noise on [0, 1), which breaks the ties between equal counts so that every gene receives exactly the same set of transformed values, and each gene’s values were replaced by the rank-inverse-normal transform (RINT) in Blom’s form 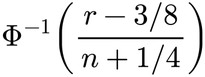 of their rank r among the n = 10,000 cells (Blom 1958). After this transformation every gene has the same distribution across cells, so no gene keeps a characteristic position in the within-cell ranking (the standard deviation of the per-gene mean rank falls from 59.9 to 1.2 positions) and the co-occurrence that arises from similar abundance disappears (Spearman correlation 0.14 between the Rank-PMI matrices before and after), while the pattern of rank correlations between genes is kept (Spearman correlation 0.97 between the gene–gene rank-correlation matrices), with their magnitudes reduced by the dequantization noise (AUROC of Pearson co-variation against the simulated GRN 0.67 before and 0.68 after). The transformed values were used both for ranking and as log-normalized expressions. Rank-PMI and co-variation were recomputed for each version, and rank-only transformers were trained on each version exactly as on the original corpus.

### GRN recovery

#### Gene-pair scores and candidate pairs

Each representation or statistic gives a score for a putative edge from a TF to a gene: a model similarity, the cosine between PCA loadings or VAE decoder rows, Rank-PMI, or the absolute co-variation, because a repressive edge produces a negative correlation. Model scores were used with their sign. As in Ye et al. (2026), the candidate pairs are restricted to pairs whose source is a TF of the reference and whose target is a gene of the reference gene set, and a candidate pair is positive if it is an edge of the reference. Recovery is the area under the receiver operating characteristic curve (AUROC) of the scores over the candidate pairs, computed with scikit-learn (Pedregosa et al. 2011).

#### Simulated data

The reference is the simulated GRN, and the candidate pairs are the 9,114 pairs from a TF to a non-housekeeping gene, of which 337 are edges; Fig. 3b,c report their AUROC. To trace the origin of false positives (Supplementary Fig. 3b), the 337 highest-scoring negatives were compared with 337 negatives drawn at random, and enrichment is the ratio of their mean Rank-PMI.

#### Corpus-size series

Rank-only transformers of three sizes, with model dimension, layers, heads and feed-forward dimension of 64/2/4/256, 128/4/4/512 and 256/6/8/1,024, were trained on all cells of each nested corpus with either the masked objective above or a next-token objective with a causal mask, for 500 epochs with the optimizer settings above and three seeds. Their static embeddings were scored for GRN recovery and for alignment with each corpus’s Rank-PMI with K = 100 and with its co-variation; their hidden states and attention, computed on 1,348 cells of each corpus drawn with seed 42 from its validation cells, were scored for GRN recovery. For reference, the VAE of the simulated-data comparison was trained with the same settings on all cells of each corpus with three seeds.

#### U2OS cells

The reference is the BEELINE non-specific ChIP-seq network for humans (Pratapa et al. 2020), matched to genes by symbol, and all rows of Fig. 3d were scored on the same 2,067 genes, those covered by every representation. For each TF, the candidate pairs run from that TF to every other of these genes, and Fig. 3d reports the AUROC averaged over the 47 TFs with at least ten ChIP-seq targets. Averaging over TFs gives each TF equal weight; the pooled AUROC over all candidate pairs would be dominated by the 12 TFs that hold 70% of the 3,943 edges in this set. Two rows were compared over the same 47 TFs with the Wilcoxon signed-rank test on their per-TF AUROCs (Supplementary Table 1). For the transformers trained on U2OS cells, the hidden states of the final checkpoint of each model were averaged over the held-out cells and compared by cosine, and per-TF AUROC was averaged over the three seeds.

#### Expression statistics as gene-pair scores

The statistics of the 1,146 cells and of the 100,000 scTab cells were entered as gene-pair scores in the same way, with co-variation used as its absolute value, as for the simulated data: PCA loadings, fitted on the 2,233 panel genes for the U2OS cells and on all 19,331 scTab genes for the scTab cells, co-variation, and Rank-PMI with K = 2,048, computed over all detected genes with positive PMI taken over the full gene set, then restricted to the 2,067 genes. K = 2,048 is about a quarter of the median 8,655 genes detected in a U2OS cell and equals the input length of Geneformer V1 and the sequence length of Genecorpus-30M: genes are ordered as by the Geneformer tokenizer, with counts normalized to 10^4^ per cell and divided by each gene’s non-zero median in the same cells, and two genes co-occur in a cell when both are among its 2,048 highest-ranked genes, the genes of that cell’s Geneformer V1 input. Rank-PMI with K = 100, 500 and 1,000, co-detection PMI of the scTab cells, in which two genes co-occur when both are detected in the cell without truncation, Rank-PMI of Genecorpus-30M with K = 100, 500 and 2,048, and low-rank factorizations of corpus Rank-PMI are given in Supplementary Table 2. The factorization follows the observation that an embedding trained on a co-occurrence objective implicitly factorizes the PMI matrix (Levy and Goldberg 2014): the leading 50 eigenvectors of the symmetrized positive-PMI matrix serve as a 50-dimensional gene embedding, scored by the cosine between rows.

#### Scores after regression on a corpus statistic (Supplementary Table 2)

To test whether a representation carries ChIP-seq information beyond a scTab statistic, the absolute co-variation, the Rank-PMI with K = 2,048, or both, each TF’s ranked scores were replaced by their residuals after least-squares regression on the ranked statistic of the same TF, and these residuals were scored in the same way.

#### Supervised probe

An XGBoost regressor (Chen and Guestrin 2016) with 200 trees, maximum depth 6, learning rate 0.1, row and column subsampling of 0.8 and seed 42 predicts the ChIP-seq binding score of a TF at a target gene, the ChIP-Atlas target-gene score within 5 kb of the transcription start site averaged over experiments (Oki et al. 2018; Zou et al. 2024), from the concatenated vectors of the two genes in one representation, fitted on training pairs by squared error. Thirteen ChIP-profiled proteins, mostly TFs, had binding scores for at least five genes in the 2,233-gene panel, giving about 20,000 TF–target pairs. The representations were PCA loadings of the 1,146 cells and of the 100,000 scTab cells; the co-variation profiles of the same two cell sets, in which a gene’s vector is its row of the Pearson correlation matrix over the panel genes (all 2,233 for the U2OS cells, the 2,167 present in scTab for the scTab cells); the 50-dimensional factorization of scTab Rank-PMI (K = 2,048); and the released SCimilarity, Geneformer and scGPT models without fine-tuning; Supplementary Table 3 adds the fine-tuned models. Each representation was evaluated on the TF–target pairs among the genes it covers, from 19,821 pairs for SCimilarity to 20,740 for PCA and co-variation. Performance on a split is the Spearman correlation between predicted and observed scores within each held-out TF with at least ten test pairs, averaged over these TFs. A random split over pairs lets the same TF and target genes appear in training and test pairs, which inflates the performance of pair-input predictors (Park and Marcotte 2012). We therefore evaluated three settings: random five-fold splits over pairs; leave-one-TF-out splits with the target-gene vector as the only input, which measure how much of the binding score is predictable from the target gene alone; and leave-one-TF-out splits combined with five folds over target genes, in which test pairs share neither the TF nor the target gene with training pairs. On this strictest split each representation was compared with the PCA of the 1,146 cells by the Wilcoxon signed-rank test over the 13 TFs (Supplementary Table 4).

### CRISPRi effects within and across T-cell states

#### Gene pairs and transitions

All analyses use pairs of a knocked-down gene and a target gene with a finite CRISPRi effect, excluding pairs of a gene with itself. A gene pair entered an analysis only if both genes had hidden states from at least 100 cells and, for attention, were present together in at least 100 panel cells, in the state analysed or in both states compared. Changes between states were computed for each transition from an earlier to a later state, Rest to 8 h, Rest to 48 h and 8 h to 48 h, and gene-wide changes were removed as defined above (Fig. 4c,d). Confidence intervals of every correlation in this section come from 1,000 bootstrap resamples of knocked-down genes.

#### Within-state correlation (Fig. 4b)

In each state, the absolute value of the CRISPRi effect was correlated with each relation, a model similarity, Rank-PMI or the absolute value of co-variation, by the Spearman correlation and by the partial correlation of their ranks given the ranks of the mean expression and of the detection rate of the knocked-down gene and of the target gene. Each value used 3,000,000 pairs sampled with replacement (seed 20261026) among the pairs that passed the thresholds above: for static embeddings and hidden states, the hidden-state threshold of that model; for attention, also its attention threshold; for co-variation and Rank-PMI, the hidden-state thresholds of both models. The Spearman correlation between the mean expression of the target gene and the absolute value of the CRISPRi effect is shown as a reference.

#### Tracking of co-occurrence and co-variation (Fig. 4c)

On all pairs with a finite CRISPRi effect in both states, the change in model similarity was related to the change in each of the two relations while controlling for the other. With all changes taken after removal of gene-wide changes, Fig. 4c reports

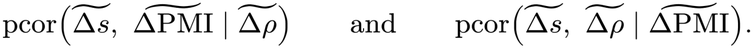

#### CRISPRi-effect tracking (Fig. 4d)

This analysis asks whether the change in a relation between a knocked-down gene and a target gene follows the change in the CRISPRi effect of the knocked-down gene on the target gene. It used all pairs with a detectable effect, an adjusted P below 0.1 in at least one of the two states, as in pairs without a detectable effect the change in effect is measurement noise that pulls every correlation towards zero (Supplementary Fig. 5). For a relation *u*, Fig. 4d reports the partial correlation between its change and the negative change in CRISPRi effect, given the change in the other relation,

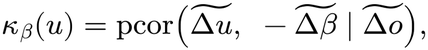

where *o* is Rank-PMI when *u* is co-variation, co-variation when *u* is Rank-PMI, and both when *u* is a model similarity. With the sign convention defined above, a positive value means that the relation changes with the CRISPRi effect as co-variation does, for activating and for repressive pairs. Co-variation, co-occurrence and the hidden states of both models were scored on one common set of pairs in which both genes passed the hidden-state threshold of both models, and each model’s attention on the pairs that passed its hidden-state and attention thresholds. Supplementary Fig. 5 shows *κ*_*β*_ also on all pairs, a random sample of 3,000,000 pairs per relation or, for scGPT attention, all 797,241–1,054,606 pairs.

### Perturbation-response prediction

#### Reproduction of the benchmark (Supplementary Fig. 6)

We reproduced the benchmark of Palla et al. (2026), which predicts the response of unseen perturbations in CD4^+^ T cells stimulated for 48 h, with the authors’ code and evaluator, rebuilding the data object with their processing script and the splits with their split code; the rebuilt object holds 2.5% more perturbations than published. In the benchmark, the response of a perturbation is its treatment effect, the perturbed minus the control mean of log-normalized pseudobulk expression over 8,918 genes, and the mean baseline predicts every test perturbation by the mean effect of the training perturbations. It uses no information about the perturbed gene. Its four primary metrics, relative mean squared error and cosine similarity on the 20 most differentially expressed genes, phenocopy AUROC and phenocopy recall at 10, were compared with the published values to check the rebuilt data object, splits and metrics.

#### Task

The benchmark describes each perturbed gene by external knowledge features that are the same in every state, such as ESM-2 or BioGPT embeddings, so it cannot test representations that change with the cell state. We kept its prediction target, the responses 48 h after stimulation, and computed every state-dependent representation of the perturbed gene from the non-targeting cells at rest and after 8 h of stimulation, the two earlier time points of the same screen, so that each representation is measured before the response it predicts. This follows the context-generalization setting of recent benchmarks (Roohani et al. 2025; Wu et al. 2025; Cui et al. 2026). We used the 4,731 perturbations of the benchmark whose targeted gene passed the filter above. The response of a perturbation *p* is the vector *δ*_*p*_ of the CRISPRi effects of its targeted gene at 48 h on the 7,760 target genes. The responses of the training perturbations are observed and those of the test perturbations are predicted; the non-targeting cells at 48 h are not used. We used the benchmark’s ten frozen random splits of the perturbations into training, validation and test sets, five built for each of two donors; the responses and features pool all four donors.

#### Features

As in Palla et al. (2026), a candidate representation *E* describes a perturbation by the vector of its targeted gene, one vector per state if the representation depends on the state, and this vector is the predictor’s only input. It was standardized on the training perturbations, and vectors wider than 16 columns were reduced to their first 16 principal components fitted on the training perturbations.

#### Prediction

As in Palla et al. (2026), the response is predicted through its principal components. The responses of the training perturbations are centred on their mean and projected on their 16 leading principal axes. A predictor is fitted on the training perturbations to predict these 16 component scores from the features by squared error. The predicted response 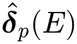 of a test perturbation is the training mean plus the predicted scores mapped back through the 16 axes. The benchmark’s mean baseline predicts the training mean for every test perturbation,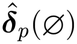, and uses no feature of the perturbed gene; it is the reference of every gain.

#### Predictors

CatBoost (Prokhorenkova et al. 2018) predicts the 16 components jointly, with a multi-target RMSE loss, 1,000 iterations, depth 6, L2 regularization 3 and seed 42. The other predictors are fitted per component, as in Palla et al. (2026): scikit-learn HistGradientBoosting (Pedregosa et al. 2011) with 300 iterations, learning rate 0.1, maximum depth 6, L2 regularization 3 and early stopping; TabICL (Qu et al. 2025; package 2.0.1, v2 regressor checkpoint) with 8 estimators; and TabPFN (Hollmann et al. 2025; package 9.0.0 with its default v3.5 weights) with 8 estimators, inputs wider than 64 columns reduced to 64 principal components fitted on the training perturbations, and the pretraining size limits lifted.

#### Performance and gain

Performance *Q*_*ν*_(*E*) in split *ν* is the cosine similarity between the predicted and the observed response, averaged over the test perturbations *P*_test_ of the split. The gain *G*(*E*) of a representation is its performance minus that of the mean baseline on the same test perturbations, averaged over the ten splits,

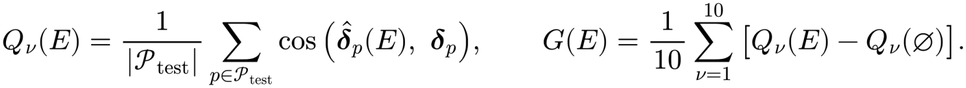

The ten splits are random partitions of the same perturbations, so the split-level gains are not independent, and the standard error of the gain uses the correction for overlapping random splits (Nadeau and Bengio 2003):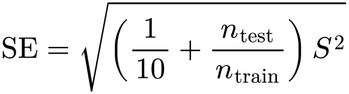, where *S*^*2*^ is the sample variance of the ten split-level gains *Q*_*ν*_(*E*) − *Q*_*ν*_(∅) and *n*_test_/*n*_train_ = 1/3 is the ratio of the mean numbers of test and training perturbations of a split. The 95% confidence interval spans 1.96 standard errors on either side. The standard errors of differences between gains are corrected in the same way.

#### Candidate representations (Fig. 5b)

The benchmark’s external knowledge features comprise cell-painting profiles (Funk et al. 2022), BioGPT text embeddings (Luo et al. 2022), ESM-2 protein-language-model embeddings (Lin et al. 2023), STRING network embeddings at medium and highest confidence (Szklarczyk et al. 2022) and DepMap CRISPR gene effects (Tsherniak et al. 2017; Dempster et al. 2021). scFM representations are the perturbed gene’s static embedding, its hidden-state vector at rest and at 8 h and its attention to every target gene at rest and at 8 h. CRISPRi responses of the same gene in other cell lines were computed from pseudobulk profiles of K562 (genome-wide screen) and RPE1 (Replogle et al. 2022) and of Jurkat and HepG2 (Nadig et al. 2025) as 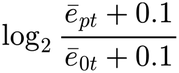, where *ē*_*pt*_ and *ē*_*0t*_ are the mean expression of gene *t* in counts per 10^4^ in the cells of perturbation *p* and in non-targeting cells of the same line, for perturbations with at least 20 cells.

#### Encodings of the cross-cell-line responses

The same perturbed cells were also encoded by an scVI model (Lopez et al. 2018) trained per cell line with scvi-tools (Gayoso et al. 2022), with 32 latent dimensions, no batch key, seed 0, early stopping and at most 30 epochs for K562 and 50 for the other lines; K562 was subsampled to at most 40 cells per perturbation and all control cells. A perturbation is represented by the shift of its cells’ mean latent position from that of control cells, or by the log ratio of the two decoded means. The same cells were encoded by the cell embeddings of pretrained Geneformer V2-104M, the start token of the penultimate layer, and of scGPT, the L2-normalized start-token output, as the shift of the mean embedding of perturbed cells from that of control cells. As the simplest cell-level compression, the same cells were encoded by PCA with 32 components (randomized solver, seed 0), fitted on all these cells on log1p expression normalized to 10^4^ counts per cell over the 2,000 genes of highest variance, and a perturbation is represented by the shift of its cells’ mean principal-component scores from those of control cells. In Fig. 5b the raw responses and each of these encodings enter with the four lines together, one group per line; a perturbation that a line does not cover takes the training mean of that line’s group.

#### Encoded versus raw cross-cell-line responses (Fig. 5d)

Encoded and raw cross-cell-line responses, of one line or of the four lines together, were compared by the gain of the encoded responses minus the gain of the raw responses, *G*(*E*_enc_) − *G*(*E*_raw_), on the CD4^+^ perturbations covered by the same lines, paired over perturbations and splits, with 95% confidence intervals from the corrected standard error of the ten split-level differences. Fig. 5d shows the gain of each encoding and of the raw responses; the error bars of the encoded bars are the intervals of this paired difference.

#### Contextual representations versus static embedding (Supplementary Fig. 7)

Hidden states and attention were compared with the static embedding of the same model by the gain of the hidden state, or of attention, minus the gain of the static embedding, *G*(*E*_hidden_) − *G*(*E*_static_) and *G*(*E*_attention_) − *G*(*E*_static_), computed under the default pipeline and under variants that each changed one step: the candidate at full width; HistGradientBoosting, TabICL or TabPFN as predictor; a non-negative matrix factorization output basis or 128 output components; or an empirical-Bayes-shrunk target. The 95% confidence interval of the difference comes from the corrected standard error of the ten split-level differences. For the shrunk target, each element *δ*_*pt*_ of a response was replaced by 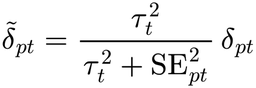 where SE_*pt*_ is its standard error and 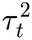 is the variance of target *t* over the training perturbations beyond its sampling noise, floored at 0.05 times that variance.

## Statistics and reproducibility

Alignments are Spearman correlations over all gene pairs unless a sample of pairs is stated. Error bars show the standard deviation over three training seeds for models trained from scratch, the standard error over TFs for per-TF AUROC and the probe, 95% bootstrap confidence intervals over knocked-down genes for the CRISPRi analyses, and 95% confidence intervals from the corrected standard error over the ten splits for the prediction benchmark, which describe variation over the frozen splits of a fixed data set rather than over new donors or experiments; Supplementary Fig. 6 shows the reproduced standard deviation in units of the published one, and merged rows of Fig. 5b show the mean over their member representations with the range as bar. Paired comparisons over TFs use the two-sided Wilcoxon signed-rank test. No data were excluded beyond the filters stated above. Models trained from scratch, the U2OS analyses and the supervised probe were run in Python 3.11 with PyTorch 2.5, NumPy (Harris et al. 2020), SciPy 1.17 (Virtanen et al. 2020), pandas (McKinney 2010), anndata 0.12 (Virshup et al. 2024), scanpy 1.11 (Wolf et al. 2018), scikit-learn 1.8, XGBoost 3.2 and Hugging Face Transformers 4.44 (Wolf et al. 2020); hidden states and attention on CD4^+^ T cells were extracted with Python 3.10, PyTorch 2.0 and Transformers 4.48; the prediction benchmark ran in Python 3.11 with PyTorch 2.14, scikit-learn 1.9, CatBoost 1.2, TabICL 2.0 and TabPFN 9.0; the scVI models were trained with scvi-tools 1.1.2 and PyTorch 2.0 in a separate Python 3.10 environment.

## Data availability

The genome-wide CRISPRi Perturb-seq data of CD4^+^ T cells (Zhu et al. 2026) are available via GEO under accession GSE314342, and the processed release used by the benchmark of Palla et al. (2026) is available via the CZI Virtual Cells Platform at s3://genome-scale-tcell-perturb-seq/marson2025_data/. The U2OS cell cycle dataset (Mahdessian et al. 2021) is available via GEO under accession GSE146773. Instructions for downloading the scTab corpus (Fischer et al. 2024) from the CELLxGENE Census, together with the partitions used here, are available via GitHub at https://github.com/microsoft/scFM-dataselection and via Zenodo at https://doi.org/10.5281/zenodo.19173545 (DenAdel et al. 2026). Genecorpus-30M (Theodoris et al. 2023) is available via Hugging Face at https://huggingface.co/datasets/ctheodoris/Genecorpus-30M. The K562 and RPE1 Perturb-seq data (Replogle et al. 2022) are available via scPerturb on Zenodo at https://doi.org/10.5281/zenodo.7041849, and the Jurkat and HepG2 data (Nadig et al. 2025) via GEO under accession GSE264667. The BEELINE reference networks (Pratapa et al. 2020) are available via Zenodo at https://doi.org/10.5281/zenodo.3701939, and ChIP-seq target-gene scores via ChIP-Atlas at https://chip-atlas.org (Oki et al. 2018; Zou et al. 2024). The external knowledge features of the benchmark are available via the PRESAGE data distribution on Zenodo at https://doi.org/10.5281/zenodo.15587986. Simulated data and derived matrices will be deposited in a public repository on publication.

## Code availability

Analysis code will be made available on publication. The benchmark of Palla et al. (2026) is available via GitHub at https://github.com/royerlab/tfm-perturbation. Geneformer V2-104M and V2-316M (Theodoris et al. 2023) are available via the Hugging Face repository at https://huggingface.co/ctheodoris/Geneformer. scGPT (Cui et al. 2024) is available via GitHub at https://github.com/bowang-lab/scGPT, where the whole-human checkpoint is also linked; we used release 0.2.4. SCimilarity (Heimberg et al. 2024) is available via GitHub at https://github.com/Genentech/scimilarity, and its model v1.1 via Zenodo at https://doi.org/10.5281/zenodo.10685499. scVI (Lopez et al. 2018) is available via scvi-tools at https://scvi-tools.org (release 1.1.2; Gayoso et al. 2022). CatBoost (release 1.2.10; Prokhorenkova et al. 2018) is available via GitHub at https://github.com/catboost/catboost, TabICL (release 2.0.1; Qu et al. 2025) at https://github.com/soda-inria/tabicl and TabPFN (release 9.0.0; Hollmann et al. 2025) at https://github.com/PriorLabs/TabPFN. dyngen (release 1.1.1; Cannoodt et al. 2021) is available via CRAN at https://cran.r-project.org/package=dyngen.

## Author contributions

W.W. conceived the study, with input from Z.X., Y.G. and D.K. Z.X. designed and performed all experiments, prepared the figures and wrote the manuscript. Y.G. contributed to the discussion of the experimental design and revised the manuscript. Y.J. contributed to the mathematical formulation and revised the manuscript. F.P.C. contributed to discussions and reviewed the manuscript. F.J.T. reviewed the manuscript. W.W. and D.K. advised on the experimental design and supervised the work and the writing of the manuscript.

