## Supplementary Material for "Cells are not sentences: rank-based tokenization in single-cell foundation models limits the capture of gene regulation"

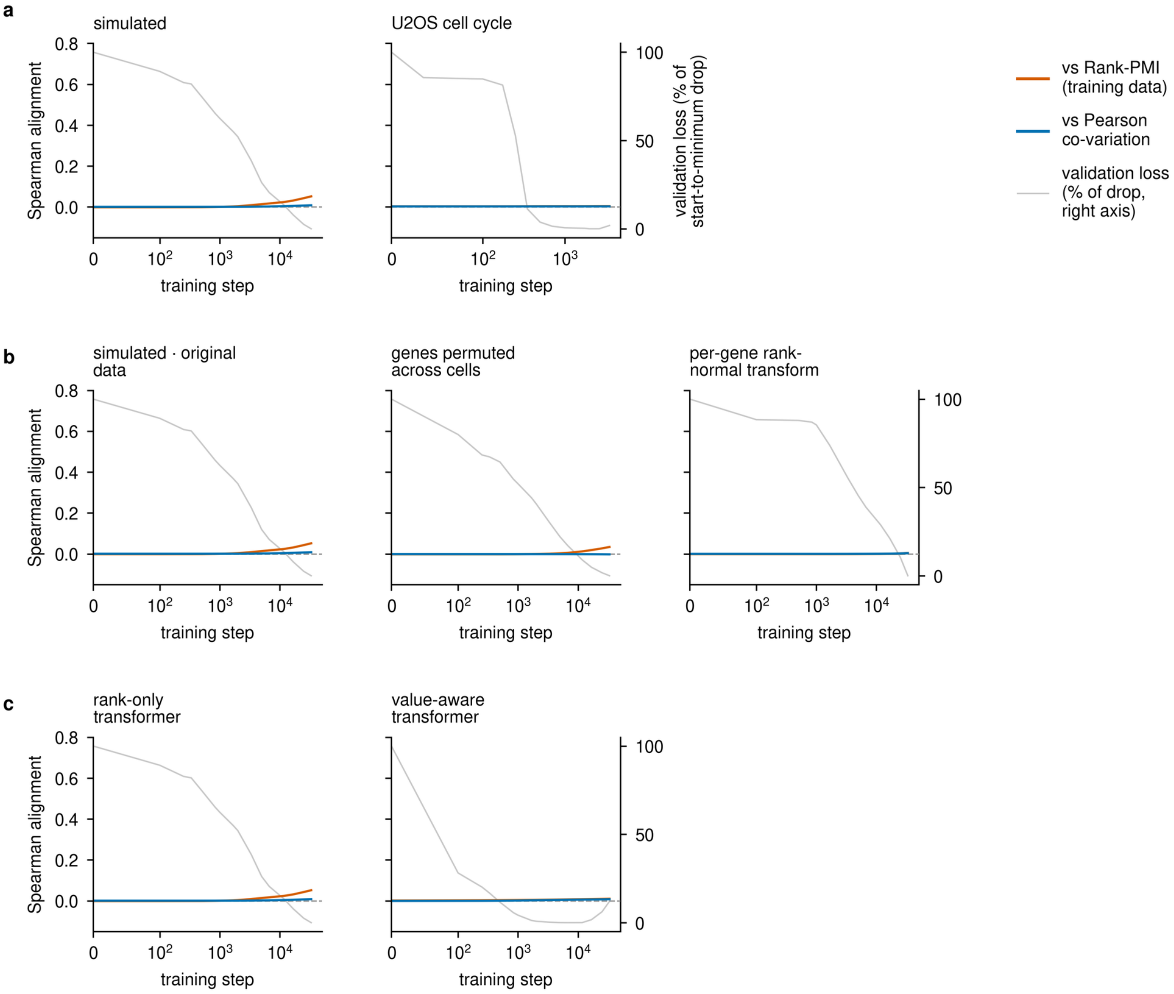


**Supplementary Fig. 1 | The static gene embedding stays close to zero alignment with both relations during training**

Alignment of the static gene embedding, the row of the input embedding table, with Rank-PMI and Pearson co-variation over the course of training; mean ± s.d. over three seeds, grey line the validation loss as in Fig. 2. a, Rank-only transformers on simulated and U2OS cell cycle data (the models of Fig. 2a). b, Rank-only transformers on the three versions of the simulated corpus (Fig. 2b). c, The rank-only and the value-aware transformer on the simulated data (Fig. 2c); the VAE's decoder cosine is shown in Fig. 2c.

### Supplementary Information

Cells are not sentences: rank-based tokenization in single-cell foundation models limits the capture of gene regulation

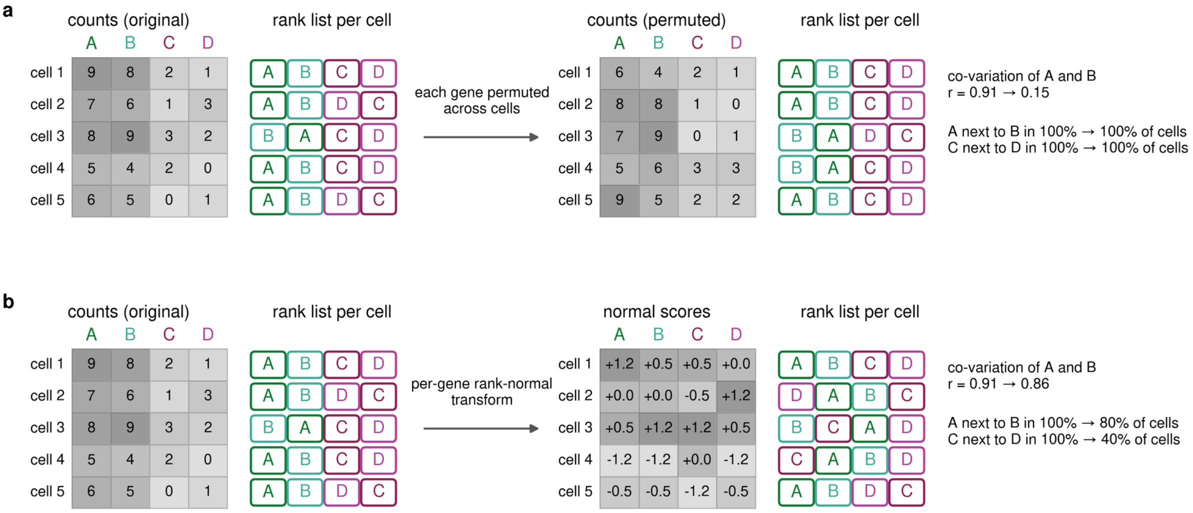



**Supplementary Fig. 2 | The two ablations of the simulated training data on a toy example**

Five cells and four genes: A and B are abundant and co-vary, C and D are scarce. Left, the count matrix and each cell's rank-ordered gene list, which is what a rank-only model reads. a, Each gene's counts are permuted independently across cells. Every gene keeps its distribution, so A and B stay at the top and C and D at the bottom of every list, while the co-variation of A and B is removed. b, Each gene's counts are replaced by their rank-inverse-normal transform across cells. Every gene then has the same set of values, so a gene is near the top of a list only in the cells where it is high for its own distribution; A and B still sit together where they co-vary, and C and D no longer sit at the bottom. Numbers on the right are computed on the toy data; the corresponding values on the 10,000-cell corpus are given in Methods.

### Supplementary Information

Cells are not sentences: rank-based tokenization in single-cell foundation models limits the capture of gene regulation

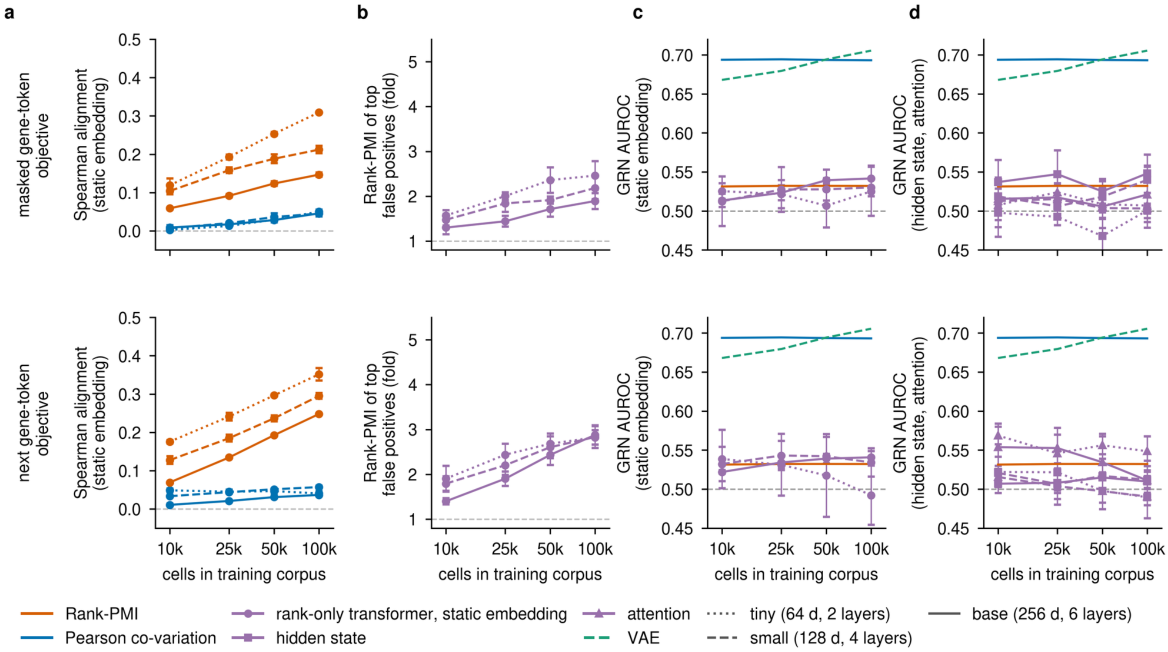


**Supplementary Fig. 3 | Larger simulated corpora strengthen alignment with co-occurrence without improving GRN recovery**

Rank-only transformers were trained from scratch on nested dyngen corpora of 10,000 to 100,000 cells at three model sizes (line style). In each panel, the top axes show the masked gene-token objective and the bottom axes the next-gene-token objective. Mean ± s.d. over three seeds. a, Spearman correlation over all gene pairs between the cosine of static gene-token embeddings and the Rank-PMI ($K = 100$; orange) or the Pearson co-variation (blue) of the training corpus. b, Mean Rank-PMI of the 337 highest-scoring non-edges by static-embedding cosine, divided by that of 337 random non-edges; dashed line, no enrichment. c, AUROC of the static-embedding cosine against the 337 edges of the simulated GRN. d, The same AUROC for the cosine of contextual hidden states (squares) and for attention (triangles). In c and d, the AUROC of Pearson co-variation (blue) and Rank-PMI (orange) of the same corpora and of the decoder of a VAE trained on them (green, dashed) are shown for reference; dashed grey line, chance.

### Supplementary Information

Cells are not sentences: rank-based tokenization in single-cell foundation models limits the capture of gene regulation

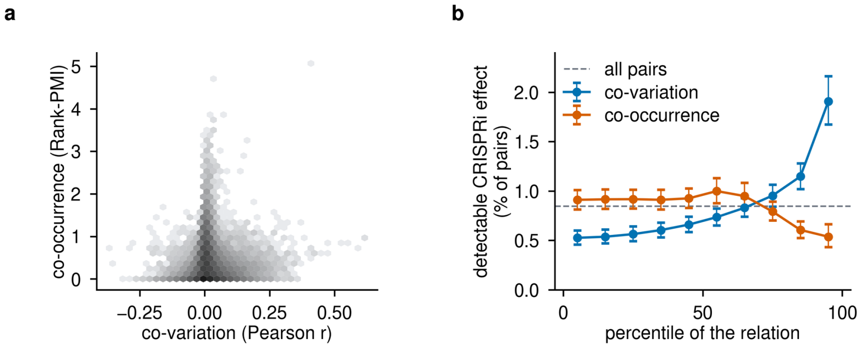


**Supplementary Fig. 4 | Co-variation, not co-occurrence, marks gene pairs with a CRISPRi effect in $CD4^+$ T cells**

a, Density of 300,000 random gene pairs by co-variation (Pearson correlation of log-normalized expression) and co-occurrence (Rank-PMI, $K = 1,000$) in non-targeting $CD4^+$ T cells 48 h after stimulation; darker hexagons hold more pairs (log scale). Spearman correlation between the two, 0.09. b, Percentage of knocked-down-gene × target pairs with a detectable CRISPRi effect at 48 h (adjusted $P < 0.1$), in deciles of |co-variation| and of co-occurrence computed from the non-targeting cells; dashed line, all 46,347,089 pairs (0.85%). Error bars, 95% confidence intervals from 1,000 bootstrap resamples of knocked-down genes.

### Supplementary Information

Cells are not sentences: rank-based tokenization in single-cell foundation models limits the capture of gene regulation

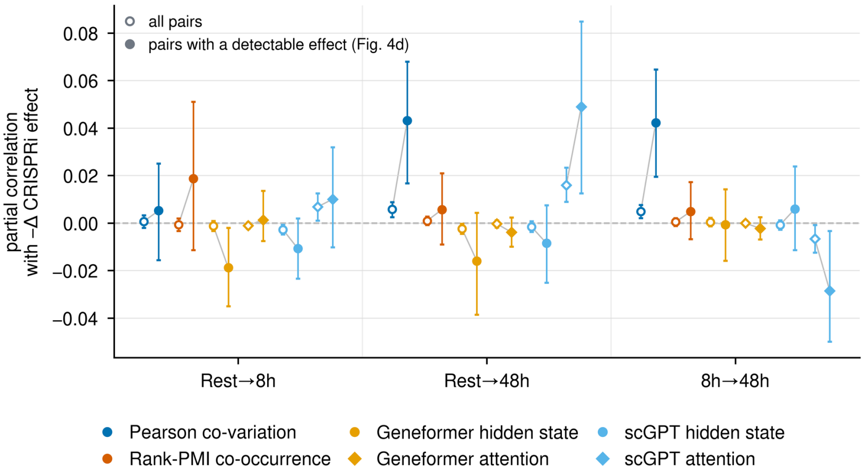


**Supplementary Fig. 5 | CRISPRi-effect tracking on all pairs and on pairs with a detectable effect**

Partial correlation between the change in a relation and the negative change in CRISPRi effect after removing gene-wide changes, as in Fig. 4d, on a random sample of 3,000,000 valid pairs, or all 797,241–1,054,606 pairs for scGPT attention (open markers), and on the pairs of Fig. 4d, which have a detectable CRISPRi effect (filled markers). Error bars, 95% confidence intervals from 1,000 bootstrap resamples of knocked-down genes.

### Supplementary Information

Cells are not sentences: rank-based tokenization in single-cell foundation models limits the capture of gene regulation

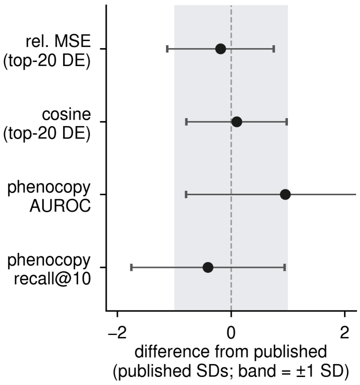


**Supplementary Fig. 6 | Reproduction of the published perturbation-response benchmark**

Mean baseline of the published benchmark on its data and frozen splits (10 folds): for each of the four primary metrics, the reproduced minus the published value in units of the published across-fold standard deviation. Relative mean squared error and cosine similarity are computed on the 20 most differentially expressed genes. Error bars, reproduced standard deviation in the same units; band, ±1 published standard deviation. Reproduced and published values: relative mean squared error 0.862 and 0.865, cosine −0.019 and −0.026, phenocopy AUROC 0.502 and 0.500, phenocopy recall at 10 0.0068 and 0.0071.

### Supplementary Information

Cells are not sentences: rank-based tokenization in single-cell foundation models limits the capture of gene regulation

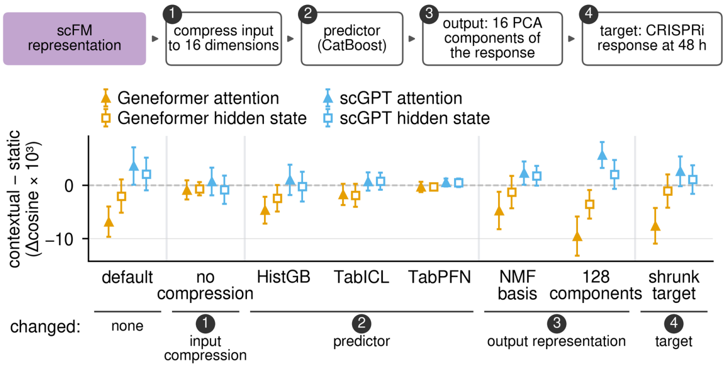


**Supplementary Fig. 7 | Attention and hidden states against the same model's static gene embedding across prediction pipelines**

Gain over the mean baseline of a model's attention or hidden state minus that of its static gene embedding, each as the predictor's only input, in the prediction of the 48-h responses from representations measured at rest and 8 h (Fig. 5b). Each group changes one step of the default pipeline shown on top: no compression keeps the candidate at full width, and the shrunk target replaces each CRISPRi effect by its empirical-Bayes estimate. Error bars, 95% confidence intervals of the paired difference over the ten splits, from the corrected standard error (Methods).

### Supplementary Table 1 | Paired comparisons of per-TF ChIP-seq AUROC (Fig. 3d)

Two gene-pair scores compared over the same 47 TFs with at least ten ChIP-seq targets among the 2,067 genes of Fig. 3d: difference of mean per-TF AUROC, number of TFs on which the first score is higher, Wilcoxon signed-rank P, Spearman correlation of the two scores' per-TF AUROCs, and the smallest mean difference detectable at 80% power with 47 TFs, $2.8 \times \text{s.d. of the paired difference} / \sqrt{47}$. For K = 100, 500 and 1,000, Rank-PMI counts two genes as co-occurring in a cell when they lie within K positions of each other in its ranked list of expressed genes; for K = 2,048, when both are among the cell's 2,048 highest-ranked genes, one Geneformer V1 input sentence.

| A | B | A − B (mean per-TF AUROC) | TFs with A > B | Wilcoxon P | Spearman of per-TF AUROC | detectable difference (80% power) |
| --- | --- | --- | --- | --- | --- | --- |
| Pearson, 1,146 cells | PCA, 1,146 cells | +0.004 | 24/47 | 0.686 | 0.435 | 0.029 |
| Pearson, scTab | Pearson, 1,146 cells | +0.024 | 30/47 | 0.045 | 0.326 | 0.040 |
| SCimilarity | Pearson, scTab | +0.004 | 22/47 | 0.830 | 0.523 | 0.035 |
| Rank-PMI K = 2,048, 1,146 cells | Rank-PMI K = 100, 1,146 cells | +0.039 | 32/47 | 0.007 | 0.313 | 0.035 |
| Rank-PMI K = 2,048, 1,146 cells | Pearson, 1,146 cells | +0.010 | 25/47 | 0.386 | 0.520 | 0.028 |
| Rank-PMI K = 2,048, 1,146 cells | PCA, 1,146 cells | +0.014 | 27/47 | 0.127 | 0.547 | 0.026 |
| Rank-PMI K = 2,048, scTab | Rank-PMI K = 2,048, 1,146 cells | +0.028 | 33/47 | 0.002 | 0.348 | 0.040 |
| Geneformer | Rank-PMI K = 2,048, 1,146 cells | +0.041 | 32/47 | 0.002 | 0.408 | 0.033 |
| Geneformer | PCA, 1,146 cells | +0.055 | 37/47 | 1.2e-05 | 0.461 | 0.033 |
| scGPT | PCA, 1,146 cells | +0.056 | 37/47 | 1.5e-05 | 0.405 | 0.032 |
| SCimilarity | PCA, 1,146 cells | +0.031 | 36/47 | 0.001 | 0.512 | 0.030 |
| PCA, scTab | PCA, 1,146 cells | +0.050 | 36/47 | 5e-06 | 0.631 | 0.028 |
| Geneformer | PCA, scTab | +0.005 | 23/47 | 0.633 | 0.595 | 0.029 |
| scGPT | PCA, scTab | +0.007 | 30/47 | 0.479 | 0.626 | 0.030 |
| SCimilarity | PCA, scTab | -0.018 | 21/47 | 0.204 | 0.607 | 0.032 |
| Geneformer | Pearson, scTab | +0.028 | 32/47 | 0.018 | 0.557 | 0.034 |
| scGPT | Pearson, scTab | +0.029 | 31/47 | 0.030 | 0.473 | 0.037 |
| Geneformer | scGPT | -0.001 | 25/47 | 0.929 | 0.791 | 0.022 |
| PCA, scTab | Pearson, scTab | +0.022 | 28/47 | 0.253 | 0.438 | 0.041 |
| Rank-PMI K = 2,048, scTab | Rank-PMI K = 100, scTab | +0.047 | 39/47 | 0.00021 | 0.311 | 0.035 |
| Rank-PMI K = 2,048, scTab | Pearson, scTab | +0.015 | 24/47 | 0.422 | 0.459 | 0.035 |
| Rank-PMI K = 2,048, scTab | PCA, scTab | -0.008 | 22/47 | 0.904 | 0.594 | 0.033 |
| Geneformer | Rank-PMI K = 2,048, scTab | +0.013 | 25/47 | 0.553 | 0.480 | 0.035 |
| scGPT | Rank-PMI K = 2,048, scTab | +0.014 | 25/47 | 0.492 | 0.483 | 0.034 |
| Rank-PMI K = 2,048, Genecorpus | Rank-PMI K = 100, Genecorpus | +0.035 | 33/47 | 0.001 | 0.513 | 0.028 |
| Geneformer | Rank-PMI K = 2,048, Genecorpus | +0.012 | 29/47 | 0.182 | 0.693 | 0.026 |
| SVD-50 of Rank-PMI K = 2,048, scTab | Rank-PMI K = 2,048, scTab | +0.003 | 21/47 | 0.929 | 0.816 | 0.018 |
| SVD-50 of Rank-PMI K = 100, scTab | Rank-PMI K = 100, scTab | -0.000 | 23/47 | 0.830 | 0.564 | 0.028 |
| value-aware transformer, hidden state | rank-only transformer of Fig. 2a, hidden state | +0.026 | 33/47 | 0.004 | 0.553 | 0.023 |

### Supplementary Table 2 | Per-TF ChIP-seq AUROC of every gene-pair score (Fig. 3d)

Mean over the 47 TFs with at least ten ChIP-seq targets among the 2,067 genes of Fig. 3d, with the standard error over TFs; for models trained with three seeds, per-TF AUROC is averaged over seeds. Rank-PMI and K as in Supplementary Table 1. SVD-50: cosine between gene loadings of the 50 leading eigenvectors of the Rank-PMI matrix. "After removing": each TF's row of scores is rank-regressed on the corresponding row of the named scTab statistic and the residuals are scored.

| gene-pair score | per-TF ChIP AUROC | s.e. over TFs |
| --- | --- | --- |
| PCA, 1,146 U2OS cells | 0.546 | 0.013 |
| Pearson co-variation, 1,146 U2OS cells | 0.550 | 0.014 |
| Rank-PMI K = 100, 1,146 U2OS cells | 0.521 | 0.009 |
| Rank-PMI K = 500, 1,146 U2OS cells | 0.532 | 0.012 |
| Rank-PMI K = 1,000, 1,146 U2OS cells | 0.537 | 0.012 |
| Rank-PMI K = 2,048 (both genes among the cell's 2,048 highest-ranked genes), 1,146 U2OS cells | 0.560 | 0.013 |
| PCA, 100,000 scTab cells | 0.596 | 0.015 |
| Pearson co-variation, 100,000 scTab cells | 0.574 | 0.014 |
| Rank-PMI K = 100, 100,000 scTab cells | 0.542 | 0.009 |
| Rank-PMI K = 500, scTab | 0.580 | 0.013 |
| Rank-PMI K = 1,000, scTab | 0.580 | 0.013 |
| Rank-PMI K = 2,048 (both genes in the cell's 2,048-gene sentence), scTab | 0.589 | 0.013 |
| co-detection PMI (both genes detected, no truncation), scTab | 0.574 | 0.013 |
| Rank-PMI K = 100, 200,000 Genecorpus-30M cells | 0.555 | 0.010 |
| Rank-PMI K = 500, Genecorpus-30M | 0.591 | 0.014 |
| Rank-PMI K = 2,048 (whole sentence), Genecorpus-30M | 0.589 | 0.014 |
| SVD-50 of scTab Rank-PMI K = 100 (loading cosine) | 0.542 | 0.013 |
| SVD-50 of scTab Rank-PMI K = 2,048 (loading cosine) | 0.591 | 0.014 |
| SVD-50 of Genecorpus-30M Rank-PMI K = 2,048 | 0.591 | 0.013 |
| SCimilarity (zero-shot) | 0.578 | 0.014 |
| Geneformer V2-316M (zero-shot) | 0.602 | 0.012 |
| scGPT whole-human (zero-shot) | 0.603 | 0.013 |
| VAE trained on the U2OS cells | 0.546 | 0.013 |
| rank-only transformer of Fig. 2a, 2,209 genes, hidden state | 0.508 | 0.009 |
| rank-only transformer of Fig. 2a, 2,209 genes, attention | 0.501 | 0.006 |
| value-aware transformer, same cells, genes and budget, hidden state | 0.534 | 0.011 |
| value-aware transformer, same cells, genes and budget, attention | 0.538 | 0.009 |
| PCA, 1,146 cells, after removing scTab co-variation | 0.540 | 0.012 |
| PCA, 1,146 cells, after removing scTab Rank-PMI K = 2,048 | 0.539 | 0.012 |
| PCA, 1,146 cells, after removing both | 0.537 | 0.012 |
| Pearson, 1,146 cells, after removing scTab co-variation | 0.540 | 0.013 |
| Pearson, 1,146 cells, after removing scTab Rank-PMI K = 2,048 | 0.535 | 0.012 |
| Pearson, 1,146 cells, after removing both | 0.534 | 0.012 |
| SCimilarity, after removing scTab co-variation | 0.564 | 0.013 |
| SCimilarity, after removing scTab Rank-PMI K = 2,048 | 0.559 | 0.013 |
| SCimilarity, after removing both | 0.553 | 0.013 |
| Geneformer, after removing scTab co-variation | 0.587 | 0.011 |
| Geneformer, after removing scTab Rank-PMI K = 2,048 | 0.575 | 0.011 |
| Geneformer, after removing both | 0.571 | 0.011 |
| scGPT, after removing scTab co-variation | 0.585 | 0.012 |
| scGPT, after removing scTab Rank-PMI K = 2,048 | 0.569 | 0.012 |
| scGPT, after removing both | 0.563 | 0.011 |
| PCA, scTab, after removing scTab co-variation | 0.575 | 0.013 |
| PCA, scTab, after removing scTab Rank-PMI K = 2,048 | 0.562 | 0.012 |
| PCA, scTab, after removing both | 0.555 | 0.012 |

### Supplementary Table 3 | Released and fine-tuned scFMs on the ChIP-seq benchmarks of Fig. 3d and 3e

Each fine-tuned model starts from the checkpoint of its released row; Methods describe the fine-tuning. Per-TF ChIP-seq AUROC as in Fig. 3d, mean ± s.e. over 47 TFs, with the paired Wilcoxon P of fine-tuned against released; supervised probe as in Fig. 3e, within-TF Spearman correlation, mean ± s.e. over held-out TFs; in the held-out-TF setting the target gene's vector is the predictor's only input.

| model | version | per-TF ChIP-seq AUROC | probe: random pairs | probe: held-out TF | probe: held-out TF and target gene |
| --- | --- | --- | --- | --- | --- |
| SCimilarity | released | 0.578 ± 0.014 | 0.340 ± 0.047 | 0.318 ± 0.046 | 0.040 ± 0.010 |
| SCimilarity | fine-tuned | 0.578 ± 0.014 (P = 0.91 vs released) | 0.333 ± 0.050 | 0.316 ± 0.047 | 0.080 ± 0.037 |
| Geneformer | released | 0.602 ± 0.012 | 0.319 ± 0.062 | 0.312 ± 0.049 | 0.061 ± 0.015 |
| Geneformer | fine-tuned | 0.601 ± 0.012 (P = 0.60 vs released) | 0.361 ± 0.042 | 0.311 ± 0.050 | 0.059 ± 0.020 |
| scGPT | released | 0.603 ± 0.013 | 0.343 ± 0.050 | 0.319 ± 0.047 | 0.088 ± 0.031 |
| scGPT | fine-tuned | 0.601 ± 0.014 (P = 0.55 vs released) | 0.351 ± 0.047 | 0.315 ± 0.048 | 0.093 ± 0.025 |

### Supplementary Table 4 | Supervised probe on held-out TFs and target genes (Fig. 3e)

Within-TF Spearman correlation between predicted and observed ChIP-seq binding scores when both the TF and the target genes are held out, for every representation in one run of the XGBoost probe of Fig. 3e, with the standard error over 13 TFs and a Wilcoxon signed-rank test over TFs against the PCA of the 1,146 U2OS cells.

| representation | within-TF Spearman (held-out TF and target gene) | s.e. over 13 TFs | − PCA, 1,146 cells | TFs better than PCA | Wilcoxon P vs PCA |
| --- | --- | --- | --- | --- | --- |
| PCA, 1,146 cells | 0.095 | 0.027 | 0 | — | — |
| Pearson co-variation profile, 1,146 cells | 0.092 | 0.033 | -0.0024 | 8/13 | 0.588 |
| PCA, scTab | 0.059 | 0.027 | -0.036 | 4/13 | 0.146 |
| Pearson co-variation profile, scTab | 0.065 | 0.027 | -0.03 | 5/13 | 0.414 |
| SVD-50 of Rank-PMI K = 2,048, scTab | 0.079 | 0.032 | -0.016 | 5/13 | 0.340 |
| SCimilarity | 0.040 | 0.010 | -0.055 | 3/13 | 0.033 |
| Geneformer | 0.061 | 0.015 | -0.033 | 5/13 | 0.127 |
| scGPT | 0.088 | 0.031 | -0.0071 | 8/13 | 0.497 |
| SCimilarity (fine-tuned) | 0.080 | 0.037 | -0.015 | 6/13 | 0.542 |
| Geneformer (fine-tuned) | 0.059 | 0.020 | -0.036 | 4/13 | 0.040 |
| scGPT (fine-tuned) | 0.093 | 0.025 | -0.0017 | 7/13 | 0.839 |
